# Beyond the noisy ground truth: when do in silico predictions outperform spatial transcriptomics observations?

**DOI:** 10.64898/2026.12.11.773232

**Authors:** Jean-Philippe Vert

## Abstract

Spatial transcriptomics (ST) measurements are routinely used as the ground truth to benchmark methods that predict gene expression from histology. Yet each measurement is itself a noisy, low-count sample of the true expression, so a prediction may be closer to the truth than the measurement it is compared with. We show that, when prediction and measurement errors are independent given the truth, the correlation between prediction and measurement factorizes into the product of their correlations with the truth. This yields a simple criterion for when the prediction is more accurate than the measurement, which can be tested from observed data alone. We provide estimators of measurement precision, a bootstrap test validated on held-out counts, and an estimate of the fraction of genes on which the prediction wins. With predictors built on the M-Optimus foundation model, we estimate that, on the scale of gene proportions, the prediction is more accurate than the Visium measurement for 35–71% of tested genes when trained on other regions of the same slide, 27% when trained on other patients, and 18% (prostate) to 32% (breast and rectum) when used zero-shot, without any training on these data. On the more precise Xenium measurements, the zero-shot prediction still wins for 8% of genes with the 5,000-gene panel and 2% with standard panels. Prediction from histology can therefore denoise, and not merely imitate, spatial transcriptomics.

## 1 Introduction

The spatial organization of gene expression within tissues is the bridge between molecular biology and physiology. From the localized microenvironments of a developing embryo to the heterogeneous landscapes of a solid tumor, where a gene is expressed is often as critical as how much it is expressed. In the last decade, spatial transcriptomics (ST) has emerged as a transformative tool that enables researchers to map the molecular architecture of tissues with increasing granularity [1].

However, the field currently faces a “precision ceiling.” In the physical world, capturing transcriptomic information requires a delicate balance between spatial resolution and detection sensitivity. High-resolution methods often suffer from low capture efficiency, leading to a high proportion of technical dropouts and significant stochasticity. Most experimental ST measurements are fundamentally limited by shot noise—the statistical uncertainty inherent in counting a finite number of discrete transcript molecules. Consequently, the “ground truth” we observe in the lab is not a perfect snapshot of a biological state, but rather a noisy, sparse sampling of an underlying continuous distribution.

While experimentalists have been working to increase capture rates, a parallel revolution has occurred in the computational domain. Recent deep-learning architectures have demonstrated an uncanny ability to predict spatial gene expression directly from routine Hematoxylin and Eosin (H&E) stained histology images [2, 3, 4, 5, 6, 7, 8, 9]. These in silico methods leverage the high-resolution morphological features of a tissue—such as cell density, nuclear pleomorphism, and extracellular matrix organization—to infer the localized transcriptomic profile. Traditionally, these models are evaluated for their ability to recapitulate experimental data, on benchmark datasets such as HER2ST [10], and increasingly against single-cell-resolution references such as 10x Xenium [11] and aggregated collections such as HEST-1k [12]; comprehensive comparisons across methods have recently been undertaken [13]. However, this evaluation framework rests on a questionable assumption: that the experimental measurement is an infallible gold standard.

This paper is born from a provocative hypothesis: Can an *in silico* prediction be more accurate than the physical measurement it was designed to emulate? If we define the “true” expression as the expectation of the experimental measurement—the signal that we would see if we could remove the stochasticity of the sampling process—then the high-resolution morphological data contained in an H&E image may actually provide a superior estimator for this truth than a single, noisy ST observation. This question was first explored by Schmauch et al. [8], who derived in a Poisson model an explicit upper bound *R*_max_ on the achievable correlation between any predictor and the experimental observations and used it both to gauge the headroom available to in silico methods and to select genes on which to train them. Our work generalizes their analysis—dropping the need for any noise model in our central identity—and extends it from an upper bound on prediction performance to a positive criterion for when an in silico predictor exceeds the precision of the experimental observation itself.

In this work, we provide a formal framework to compare the fidelity of experimental and computational gene expression mapping. Our contributions are the following:

- *A model-free criterion*. If prediction and measurement errors are independent given the true expression, the correlation between prediction and measurement is the product of their correlations with the truth (Theorem 1). Hence the prediction is closer to the truth than the measurement if and only if Corr(*P, O*) *>* Corr(*O, T*)^2^, without any assumption on the noise model.
- *Estimation and testing from observed data*. Since Corr(*O, T*) is not observed, we give plug-in estimators of the precision of the measurement on the count, proportion and log-count scales, a per-gene bootstrap test with false discovery rate control, a check on held-out counts by count splitting, and an empirical Bayes estimate of the fraction of genes on which the prediction wins, all validated in simulation.
- *Evidence that the regime is common*. With predictors built on the M-Optimus foundation model, we estimate that, on the proportion scale, the prediction is more accurate than the Visium measurement for 35–71% of tested genes when trained on other regions of the same slide, 27% when trained on other patients, and 18 to 32% when used zero-shot, against 8% and 2% on the more precise Xenium 5K and standard Xenium measurements. The wins concentrate on weakly expressed genes, and 518 genes win consistently across the slides of a prostate cohort.
- *Guidance for benchmarks*. Both correlations must be computed on the same scale; the proportion scale should be preferred to judge gene-specific predictions, since the log-count scale partly rewards the prediction of spot depth; and the prevalence of winning genes should be estimated directly rather than read from the number of significant genes, which is often several times smaller.

By shifting our perspective from “prediction as an imitation” to “prediction as a correction,” we argue that the next generation of spatial biology will not rely on physical measurements alone, but on a hybrid paradigm where computational inference actively rectifies the inherent stochasticity of the laboratory.

## 2 Setting and notation

We model respectively the true, observed and predicted expression of a given gene in a given tissue as a triple of random variables (*T, O, P*). The stochasticity arises both from (i) where the expression is measured in the tissue, and (ii) stochastic fluctuations in the observed expression at any location. Furthermore, we assume that

- *O* is independent of *P* given *T*, i.e., the observed expression depends only on the true expression and does not change if the predicted expression changes,
- *E*(*O*|*T*) = *T*, i.e., the true expression is defined as the observed expression if there was no stochastic noise.

For any random variable *X*, we denote by *µ*_*X*_ = *E*[*X*] and 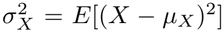 the mean and variance of *X*, respectively. For any two random variables *X* and *Y* we denote by Cov(*X, Y*) = *E*[(*X − µ*_*X*_)(*Y − µ*_*Y*_)] and 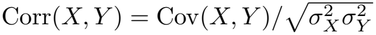 their covariance and correlation, respectively.

We define the precision of an estimator (observed *O* or predicted *P*) of the true expression *T* as the correlation between the estimator and *T* . We say the *in silico* prediction is better than the experimental observation if Corr(*O, T*) *<* Corr(*P, T*), and vice-versa.

## 3 Main result

Our first result clarifies the regimes where the *in silico* predictions and experimental observations outperform each other, in terms of quantities that depend on the unobserved true expression *T* :

### Theorem 1.

1. *The precision of the experimental observations is:*

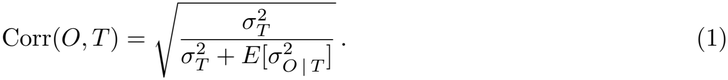
2. *Assuming σ*_*T*_ *>* 0, *the* in silico *prediction is perfect, i*.*e*., Corr(*P, T*) = 1, *if and only if*

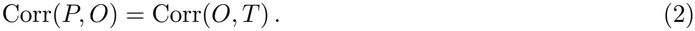
3. *Assuming σ*_*T*_ *>* 0, *the* in silico *prediction is better than the experimental observation, i*.*e*., Corr(*P, T*) *>* Corr(*O, T*), *if and only if*

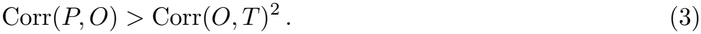

Figure 1 illustrates the different regimes characterized by Theorem 1. On the *X* axis we plot the precision of the experimental observations. We discuss in the next section how to estimate it in practice, based on its exact expression (1). If there was no experimental noise, the experimental observation *O* would be equal to the true expression *T* and the precision would be equal to 1 (green segment on the right). On the *Y* axis, we plot the correlation between the predicted *P* and observed *O* expressions. As both are observed, this can be estimated easily and is often used as a measure of performance for the prediction. The second point of Theorem 1 shows that this correlation is upper bounded by the precision of the experimental measure Corr(*O, T*), and that the *in silico* prediction is perfect when this correlation reaches its upper bound (blue diagonal). The more interesting part of the plot is the red area, where Corr(*P, O*) is below the perfect upper bound Corr(*O, T*) but above its square Corr(*O, T*)^2^: the third point of Theorem 1 clarifies that this is the regime where the prediction is not necessarily perfect, but strictly better than the experimental observations. If Corr(*P, O*) decreases below Corr(*O, T*)^2^, then the experimental observation is a better approximation to the true expression than the predicted one.

**Figure 1:**
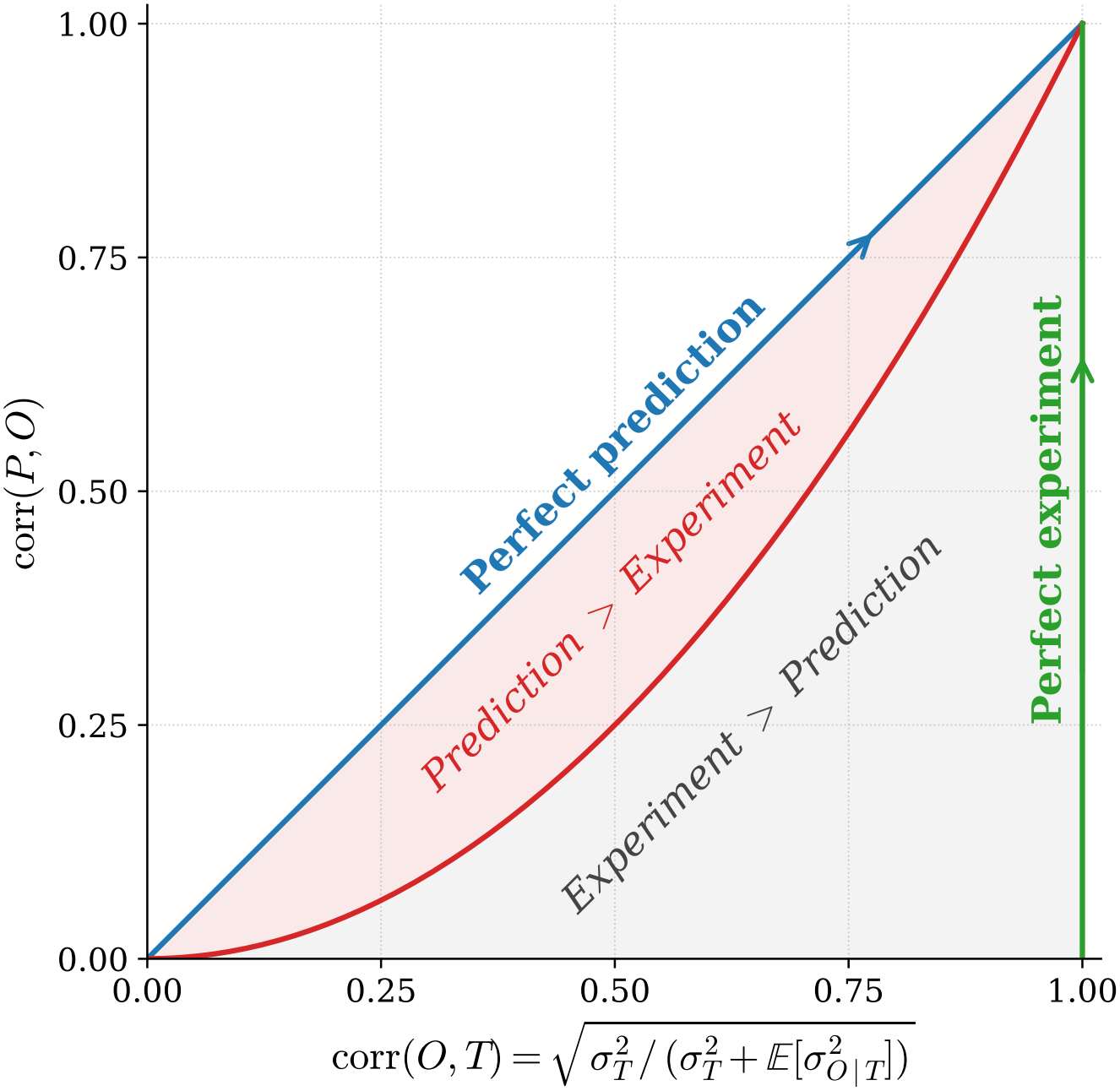
Regimes where the *in silico* prediction *P* outperforms the experimental observation *O* as estimators of the true expression *T* . The region above the diagonal *y* = *x* is unreachable, and the diagonal itself is attained if and only if the prediction is perfect (item 2 of the theorem). Between the diagonal and the parabola *y* = *x*^2^, the prediction beats the experiment (item 3). Below the parabola, the experiment is more correlated with the truth than the prediction is.

A few comments on Theorem 1 are in order. First, the assumptions of Section 2—conditional independence *O ⊥⊥P* |*T* and the equality *E*[*O* |*T* ] = *T* —are mild and impose no specific noise model: *T, O*, and *P* may equally well denote raw counts, log(1 + count) values, or any other transform of the underlying measurements, provided the conditional-mean equality is interpreted on the same scale. Practical noise models (Poisson on counts, Gaussian on log 1*p* values) only enter in Section 4 when we estimate Corr(*O, T*) from observed data. Second, item 1 generalizes the upper bound *R*_max_ derived by Schmauch et al. [8] in a Poisson noise model: their formula (their Eq. 15) is the special case of (1) where 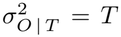, and is recovered in Section 4.2 below. Item 3 of the theorem then goes beyond this upper bound and characterizes *when* an in silico predictor exceeds the experimental precision rather than just bounding it.

## 4 Empirical evaluation

To estimate empirically in which regime we are for a given gene in a given tissue, we assume that we have access to a sample (*T*_*i*_, *O*_*i*_, *P*_*i*_)_*i*=1,…,*n*_ sampled independently from the distribution of (*T, O, P*), where *O*_*i*_ (the *i*-th experimental observation) and *P*_*i*_ (the *i*-th *in silico* prediction) are observed, for *i* = 1, …, *n*. In practice, given a tissue for which we have both an image of the tissue and an experimental spatial transcriptomics profile that measures the gene expression in *n* spots, *O*_*i*_ would be the gene expression measured in the *i*-th spot, and *P*_*i*_ would be the predicted expression in the *i*-th spot from the corresponding image. We now discuss how to estimate Corr(*P, O*) and Corr(*O, T*) from the observed empirical data.

### 4.1 Estimating Corr(*P, O*)

Both *P* and *O* are observed, so Corr(*P, O*) can be estimated by the standard empirical (Pearson) correlation:

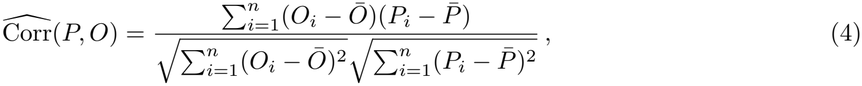

where 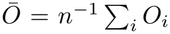 and 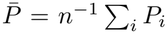. Under the assumption that (*O, P*) has finite second moments, 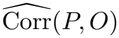 is consistent and asymptotically normal as *n → ∞*.

### 4.2 Estimating Corr(*O, T*)

Estimating Corr(*O, T*) is less straightforward, because *T* is unobserved. By Theorem 1, however, the precision of the experimental measurement only depends on 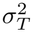 and on the average conditional variance 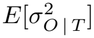, both of which can be estimated under additional structural assumptions on the noise distribution. We discuss three natural choices below.

#### Poisson model

A standard model for ST counts is to assume that *O* | *T ∼* Poisson(*T*) [14, 15, 16], in which case the conditional variance equals the conditional mean: 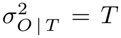 . The total-variance decomposition then gives

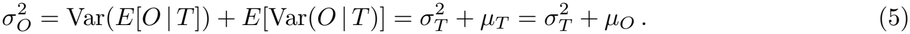

Substituting in (1) we obtain

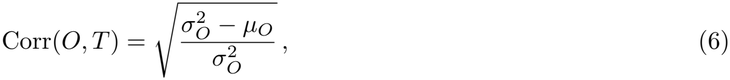

which depends only on the marginal distribution of *O*. A natural plug-in estimator is then

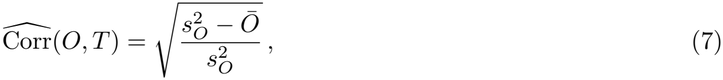

where 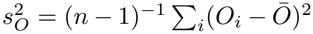. The estimator is well defined whenever 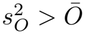, i.e. when the observed counts are overdispersed relative to Poisson noise. Since 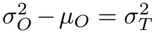 by (5), this is the sample counterpart of the condition 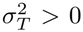 that the true expression varies across spots; when it fails, we set 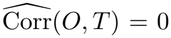.

The same closed-form expression for the precision of the experimental observation under a Poisson model was previously derived by Schmauch et al. [8] (denoted *R*_max_ in their work), where it is used as an upper bound on the achievable performance of in silico predictors and as a criterion for selecting genes on which to train. Our framework recovers this bound and additionally characterizes the regime in which an in silico predictor exceeds the precision of the observation itself.

#### Logarithmic model

ST counts are often analyzed after a log(1+*x*) transformation, both for visualization and for downstream modeling [17]. Letting *Y* = log(1 + *O*) and *M* be a predictor of *Y*, the role of the unobserved truth is played by *g*(*T*) := *E*[log(1 + *O*) | *T* ], the conditional mean in log 1*p* space. Theorem 1 applies verbatim with (*T, O, P*) replaced by (*g*(*T*), *Y, M*); in particular,

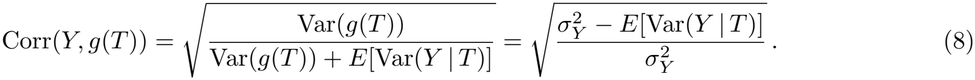

Under the Poisson model *O* |*T∼* Poisson(*T*), the conditional variance *v*(*t*) := Var(log(1 + *O*) |*T* = *t*) is a known function of *t*, computable to any precision by summing over the Poisson distribution. The unknown quantity *E*[*v*(*T*)] in (8) then depends only on the distribution of *T*, which we estimate by method of moments: we model the distribution of *T* across spots as a Gamma distribution, so that *O* is negative binomial, and choose its shape 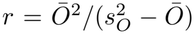 and scale 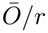 so that the mean and variance of *O* match their sample values. No posterior is involved: the fitted Gamma is used only to compute *E*[*v*(*T*)]. The plug-in estimator is

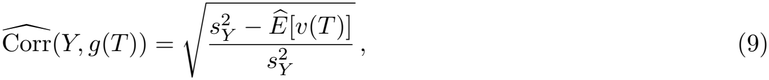

where 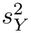 is the sample variance of *Y*_*i*_ = log(1 + *O*_*i*_) and Ê [*v*(*T*)] is the expectation of *v*(*T*) under the fitted Gamma distribution (if 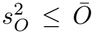, we use 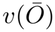). This one-dimensional integral can be computed by any standard quadrature rule; in our implementation we approximate it by the average of *v* at the midpoints of *K* intervals of equal probability under the fitted Gamma, with *K* = 64. This choice is not critical: any *K* large enough gives the same estimate, and with *K* = 64 the approximation of *E*[*v*(*T*)] is within 0.2% of exact numerical integration for means between 0.5 and 20 counts per spot and shapes between 0.3 and 10. A simpler alternative is the delta-method approximation Var(*Y* |*T*) *≈ T/*(1 + *T*)^2^, estimated by the average of *O*_*i*_*/*(1 + *O*_*i*_)^2^. We do not recommend it at the counts typical of Visium: when most counts are 0 or 1, this average underestimates the noise term and pushes 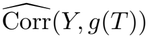 towards 1. The two estimators agree when counts are large.

#### Spotnorm model

A widely used preprocessing step is per-spot total-count normalization: at spot *i*, each gene count *O*_*ig*_ is divided by the spot’s total count 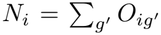, yielding the observed proportion *Õ*_*ig*_ := *O*_*ig*_*/N*_*i*_. For a fixed gene we drop the gene index and write 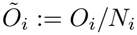. The natural latent quantity is the corresponding population proportion 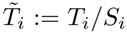 with 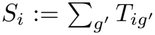 . If the per-gene counts at each spot are conditionally independent Poissons given the per-gene latent rates, the classical Poisson–multinomial connection gives

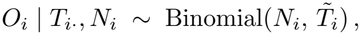

so that 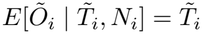 and 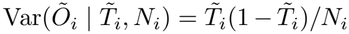. Treating the observed totals (*N*_*i*_) as known per-spot scaling factors, the assumptions of Section 2 hold with 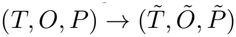, and Theorem 1 item 1 gives

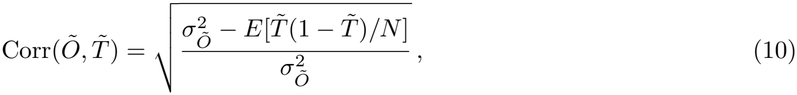

since the binomial-variance term enters the denominator of (1) and is itself the bias of 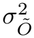 as an estimator of 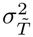 . The unobserved quantity 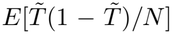 admits an exact plug-in: from 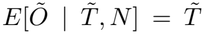 and 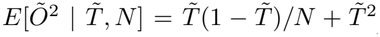, a direct calculation gives 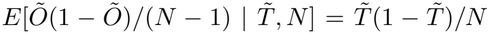, hence 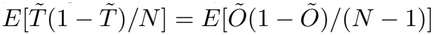. The corresponding estimator is

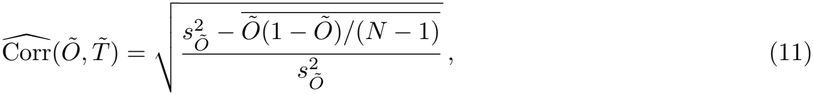

where the numerator subtracts the sample average of *Õ*_*i*_(1− *Õ*_*i*_)*/*(*N*_*i*_−1) across spots from the sample variance of *Õ*_*i*_. As in the Poisson model, the estimator is well defined whenever the sample variance of *Õ* exceeds the average binomial sampling noise. Since 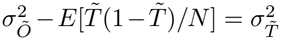, this is the sample counterpart of the condition 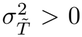 that the true proportion varies across spots; when it fails, we set 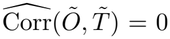.

In the limit of large per-spot totals *N*_*i*_*→ ∞* the binomial variance term vanishes and 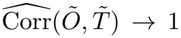, recovering the intuition that the proportion is observed without noise when the spot is sequenced deeply enough.

### 4.3 Bootstrap confidence intervals and tests

The plug-in estimators (7) and (9) are continuous functions of empirical moments of (*O, P*), so they are consistent. However, they are nonlinear (a ratio of two estimated quantities, one of which can be small), and analytic confidence intervals based on the delta method tend to be unreliable when the experimental noise dominates—precisely the regime of practical interest. We therefore recommend the nonparametric pairs bootstrap, which makes no further parametric assumptions beyond the i.i.d. sampling of (*O*_*i*_, *P*_*i*_)_*i*=1,…,*n*_.

Given a generic estimator 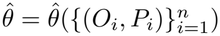—for example 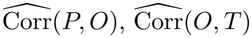, or the test statistic 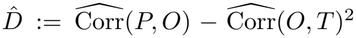 used to assess whether the prediction outperforms the experiment—the procedure is described in Algorithm 1.

#### Algorithm 1

Pairs bootstrap for correlation estimators.

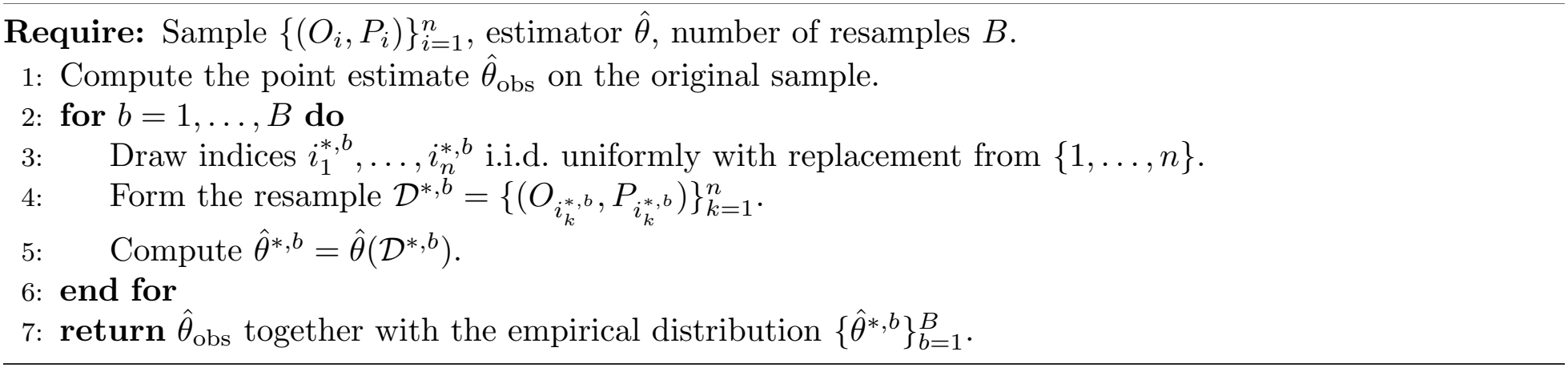

A (1 *− α*) confidence interval for the population quantity *θ* is given by the empirical *α/*2 and 1 *− α/*2 quantiles of 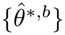 (percentile method).

We emphasize two points. First, the resampling must keep (*O*_*i*_, *P*_*i*_) paired: resampling the two coordinates independently would destroy their dependence and give intervals centered on zero. Second, on a given resample the variance estimator 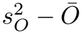 in (7) (or its log 1*p* analog) can be small or even negative, in which case 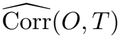 is set to 0 by convention (and 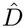 to 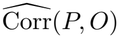. The fraction of resamples on which this clipping occurs is itself informative: when it is non-negligible, the data are at the edge of the regime where the Poisson plug-in is well-defined, and confidence intervals will be correspondingly wide.

To test whether the *in silico* prediction is significantly better than the experimental observation, we use the test statistic 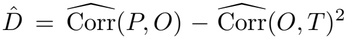. By the third point of Theorem 1, the null hypothesis Corr(*P, T*) *≤* Corr(*O, T*) is equivalent to *D* := Corr(*P, O*) − Corr(*O, T*)^2^ ≤ 0. A one-sided bootstrap *p*-value is given by the proportion of resamples on which 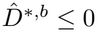, after recentering at 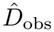. Equivalently, we report the bootstrap confidence interval for *D* and reject the null when its lower bound is positive.

### 4.4 Summary of the empirical procedure

In summary, given a sample (*O*_*i*_, *P*_*i*_)_*i*=1,…,*n*_ for a fixed gene and tissue, we proceed as follows:

1. Compute the point estimates 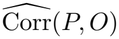 from (4) and 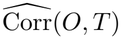 on the same scale: (7) for raw counts, (9) for log(1 + count), or (11) for per-spot proportions (Section 4.6).
2. Derive 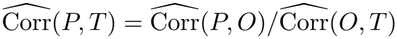 from the second item of Theorem 1, clipped to [*−*1, 1].
3. Run Algorithm 1 with *B* = 10^4^ resamples to obtain 95% confidence intervals for the three correlations and for the test statistic 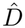.
4. Conclude that the *in silico* prediction is significantly better than the experimental observation for that gene if the lower bound of the bootstrap CI for *D* is strictly positive.

Over a panel of genes, we control the false discovery rate to name the genes on which the prediction is significantly better, and estimate the fraction of genes on which it is better as described next.

### 4.5 How many genes? Estimating the fraction on which the prediction wins

The test above answers, gene by gene, whether the prediction is significantly more accurate than the measurement, and controlling the false discovery rate over many genes yields a list of genes on which this holds with confidence. Such a list is what one needs to act on specific genes, but its length is a poor answer to a different question: on what fraction of genes is the prediction more accurate? A gene with a small positive *D* is rarely detected at a few thousand spots (Section 4.7), so the number of rejections can be much smaller than the number of genes with *D >* 0. Conversely, the fraction of genes whose point estimate 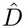 is positive overstates it, because estimation noise pushes genes with *D* slightly below zero above the parabola about as often as it pulls genes with *D* slightly above zero below it, and genes just below the parabola are typically more numerous.

We therefore estimate this fraction directly, as the proportion *π*_1_ of genes with *D >* 0 in the population of tested genes, by empirical Bayes deconvolution. For gene *g*, let 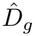 be the estimate and *s*_*g*_ its standard error, read from the bootstrap interval of Algorithm 1 as its width divided by 2 *×* 1.96. We model 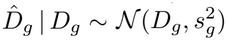, with the true values *D*_*g*_ drawn from an unknown distribution Γ, and estimate Γ by nonparametric maximum likelihood [18]: Γ is a discrete distribution on a fine grid of [*−*2, 1] (the range of *D*), and its weights maximize 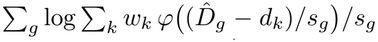, which we compute by the EM algorithm [19]. The estimate is 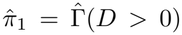 reporting 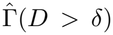 for a small *δ >* 0 in addition separates gains of negligible size. The deconvolution makes no assumption on the shape of Γ, unlike approaches that assume a unimodal distribution of effects [20]. A confidence interval is obtained by resampling the units that are independent: whole slides when several are available, since genes on a slide share spots, and genes otherwise. The classical estimators of the proportion of true null hypotheses from the distribution of *p*-values [21] are not suited here: our null hypothesis *D ≤* 0 is composite, and the many genes with *D* well below zero have *p*-values piled near one, which biases those estimators towards *π*_1_ = 0.

In short, the per-gene test (with FDR control) is the tool for naming genes on which the prediction wins; 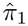 is the estimate of how many there are.

### 4.6 Practical safeguards

Applying the procedure to real data taught us four lessons, which we recommend as part of the procedure.

#### Use the same scale on both axes

Theorem 1 compares Corr(*P, O*) with Corr(*O, T*)^2^ for one and the same variable *O*. If Corr(*P, O*) is computed on log(1 + count) but Corr(*O, T*) on per-spot proportions, the two sides of (3) refer to different observations, and the comparison has no meaning; in our hands, such mixtures produced many genes above the diagonal *y* = *x*, which the theorem forbids. We therefore pair Pearson(*P*, log(1 + *O*)) with the estimator (9) (the *log-count scale*), and Pearson(*P, O/N*) with the estimator (11) (the *proportion scale*), and fit a separate predictor *P* for each scale.

#### Remove near-empty spots

The proportion *O*_*i*_*/N*_*i*_ is very noisy when the spot total *N*_*i*_ is small, and spots outside or at the edge of the tissue can have *N*_*i*_ close to zero. We keep only spots with *N*_*i*_ *≥* 0.1 *×*median(*N*).

#### Use the diagonal as a diagnostic

In the population, no point lies above the diagonal Corr(*P, O*) = Corr(*O, T*). A point estimate far above it signals that an assumption fails (for instance leakage between *P* and the noise of *O*) or that the estimator of Corr(*O, T*) is biased for that gene. We report the fraction of genes above the diagonal for every slide, and we count as “prediction better” only genes that are rejected by the test *and* lie on or below the diagonal.

#### Confirm on held-out counts

Poisson thinning, known as count splitting or data thinning [22, 23] and used for molecular cross-validation of single-cell denoising methods [24], gives a held-out check of the test. Draw 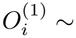 Binomial(*O*_*i*_, 1*/*2) for every gene and spot, and set 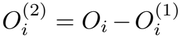. Under the Poisson model, the two halves are independent given *T* and have the same distribution. We run the test of Section 4.3 on the first half alone, i.e. at half the sequencing depth, and check each flagged gene on the second half with

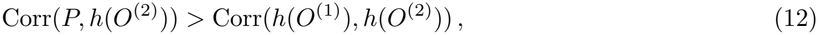

where *h* is the transform of the chosen scale (*h*(*O*) = log(1 + *O*), or *O/N* with *N* the spot total of the same half). Let *g*_1*/*2_(*T*) := *E*[*h*(*O*^(1)^) | *T* ] = *E*[*h*(*O*^(2)^) | *T* ] be the truth on that scale at half depth. Since *P* and *h*(*O*^(1)^) are both independent of *h*(*O*^(2)^) given *T*, the key identity (18) applies to both sides of (12), with *h*(*O*^(2)^) as the observation and *g*_1*/*2_(*T*) as the truth; after cancelling the common factor Corr(*h*(*O*^(2)^), *g*_1*/*2_(*T*)), inequality (12) holds if and only if Corr(*P, g*_1*/*2_(*T*)) *>* Corr(*h*(*O*^(1)^), *g*_1*/*2_(*T*)). It therefore checks, on independent counts and on any scale, the claim made by a flag at half depth: that the prediction is more accurate than the half-depth observation. It involves only Pearson correlations between observed quantities and none of the plug-in estimators of Section 4.2. The check is conservative when the two halves share spot-level noise beyond Poisson sampling, for example variation in capture efficiency, because such noise inflates the right-hand side.

### 4.7 Sample-size guidance

Before applying the procedure, an experimentalist may want to know how many spots *n* are required to detect a given improvement of the in silico prediction over the experiment. Under standard regularity conditions, 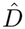 is asymptotically normal:

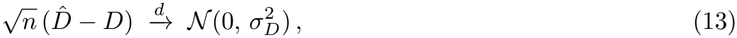

where 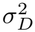 depends on the joint distribution of (*O, P*) through the asymptotic variances of 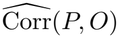 and 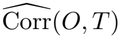 and their covariance, by the delta method applied to *D* = Corr(*P, O*)*−*Corr(*O, T*)^2^. The classical large-sample formula then gives, for a one-sided test at level *α* and power 1 *− β* against an effect of size *D*:

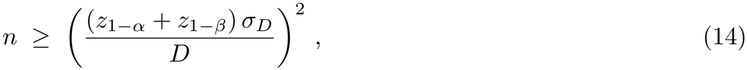

where *z*_1*−α*_ and *z*_1*−β*_ denote the corresponding standard-normal quantiles. We do not give a closed-form expression for 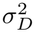 since it depends on the unknown distribution of (*O, P*) and on the noise model used to estimate Corr(*O, T*), but we make two practical observations.

First, 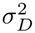 admits a free upper bound from the trivial range 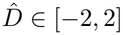 (since each correlation is in [*−*1, 1] and we square one of them), and, more usefully, can be estimated empirically from a pilot dataset by the bootstrap variance of 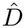 used in Section 4.3. Second, in the simulations of Section 5 we found *σ*_*D*_ *≈* 0.87 at the operating point Corr(*O, T*) = 0.7, with very little variation between *D* = 0 and *D* = 0.10. Plugging *σ*_*D*_ = 0.87 into (14) for *α* = 0.05 and power 1 *− β* = 0.80 predicts *n ≈* 470 spots to detect *D* = 0.1 and *n ≈* 1,870 spots to detect *D* = 0.05, both consistent with the simulation results in Section 5. As a rule of thumb for planning purposes, *σ*_*D*_ *≈* 1 is a safe default in the moderate-precision regime Corr(*O, T*) *∈* [0.5, 0.9] that corresponds to most published ST datasets; pilot data should be used to refine 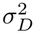 when high precision is required. We apply this procedure first on simulated data in Section 5, then on real ST data in Section 6.

## 5 Simulation study

We first validate the procedure of Section 4 on simulated data where the population correlations are known by construction, so that the bootstrap confidence intervals and the test of *D >* 0 can be checked against ground truth. The simulation also lets us visualize how the bootstrap intervals are distributed across the different regimes of Figure 1.

### Generative model

For each of *G* = 100 genes, we draw *n* = 1000 independent triples (*T*_*i*_, *O*_*i*_, *P*_*i*_) from the following model. The latent true expression *T* follows a Gamma distribution with prescribed mean *µ*_*T*_ and coefficient of variation CV_*T*_, so that *E*[*T* ] = *µ*_*T*_ and 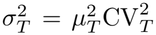 the Gamma keeps *T >* 0 at all sequencing depths. The experimental observation is *O* |*T∼* Poisson(*T*), satisfying *E*[*O* | *T* ] = *T* and matching the Poisson noise model of Section 4.2. The in silico predictor is generated as

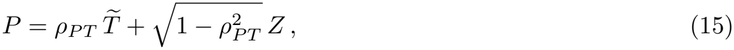

where 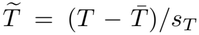 is the empirically standardized *T, Z ∼ N* (0, 1) is independent of (*T, O*), and *ρ*_*P T*_ *∈* [0, 1] is a target population correlation between *P* and *T* . By construction, *P* is independent of *O* given *T* (because *Z* is independent of *O*), and Corr(*P, T*) = *ρ*_*P T*_ in the realized sample. The population correlations are then 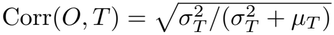 from Theorem 1 item 1, and Corr(*P, O*) = *ρ*_*P T*_ *·* Corr(*O, T*) from the key identity (18).

### Gene grid

To populate the regime plot of Figure 1, we vary three parameters across the 100 genes on a 5 *×* 4 *×* 5 grid: *µ*_*T*_ *∈ {*0.3, 1, 3, 10, 30*}* (low to high capture), CV_*T*_ *∈ {*0.3, 0.7, 1.2, 2.0*}* (low to high spatial variability of the latent expression), and *ρ*_*P T*_ *∈ {*0.1, 0.4, 0.7, 0.9, 1.0*}* (poor to perfect predictor). Light multiplicative jitter on *µ*_*T*_ and CV_*T*_ and additive jitter on *ρ*_*P T*_ desaturate the grid lines. This choice produces 61 genes for which the prediction does not improve on the experiment (Corr(*P, T*) *≤* Corr(*O, T*), equivalently *D ≤* 0) and 39 genes for which it does (*D >* 0).

### Estimation and inference

For each gene we estimate 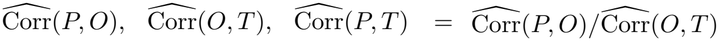 and 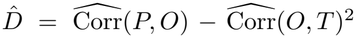 as in Section 4. Bootstrap confidence intervals are obtained by Algorithm 1 with *B* = 2,000 resamples (percentile method on the natural scale). The test of *prediction > experiment* rejects when the lower bound of the 95% bootstrap CI for *D* is strictly positive.

### Calibration

Because most genes on the 100-gene grid sit far from the boundary *D* = 0, the rejection rate restricted to the 61 null genes (0*/*61 in our run) is dominated by genes where rejection is intrinsically rare, and is not a clean estimate of the size of the test. To calibrate the test we therefore run a separate Monte Carlo experiment: at a fixed operating point Corr(*O, T*) = 0.7 (chosen by setting *µ*_*T*_ = 5 and 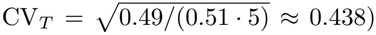, we vary the target effect *D* ∈ {0, 0.05, 0.10}, which fixes *ρ*_*P T*_ = (*D* + Corr(*O, T*)^2^)*/*Corr(*O, T*) ∈ {0.700, 0.771, 0.843}, and we estimate the rejection rate over 500 independent replicates of size *n* = 1000 with *B* = 1,000 bootstrap resamples each. We obtain a Type-I error of 0.042 at *D* = 0 (target *α* = 0.05, Monte Carlo standard error ≈0.009), a power of 0.528 at *D* = 0.05, and a power of 0.978 at *D* = 0.10. The pointwise CI coverage of the bootstrap intervals for Corr(*O, T*) and Corr(*P, O*) on the 100-gene grid is 92% and 97%, both within bootstrap accuracy of the nominal 95%.

### Interpretation

Three observations stand out. First, the bootstrap CIs visibly widen as Corr(*O, T*) approaches its upper bound; this is the expected consequence of the Poisson plug-in 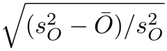becoming nonlinear and small-denominator near the regime where *T* is close to deterministic. Second, the test is well calibrated at the null boundary and has substantial power against effects of size *D* = 0.10 at *n* = 1000 spots, which is at or below the spot count of a typical Visium slide. Third, several genes whose point estimate 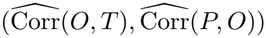 falls in the prediction-better region of the regime plot are nevertheless not flagged as significant by the test, because their CI for *D* still straddles zero; conversely no gene with a point estimate well below the parabola is incorrectly flagged. The decision rule based on the bootstrap CI for *D* is thus appropriately conservative as a screen for genes on which an in silico predictor is genuinely more accurate than the experimental measurement.

### Estimating the fraction of winning genes

We check the estimator 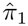 of Section 4.5 in four scenarios with the same generative model and a known fraction of genes with *D >* 0. Each data set has 400 genes and *n* = 1,000 spots, with *µ*_*T*_ drawn log-uniformly in [0.5, 5] (the low counts typical of Visium) and CV_*T*_ uniformly in [0.3, 1.5]. In three scenarios *ρ*_*P T*_ is drawn uniformly in [0, 0.75] (few wins), uniformly in [0, 1] (some wins), or from a Beta(4, 1.5) distribution (many wins). In the fourth, the true *D* is drawn from *N* (*−* 0.03, 0.03^2^), so that most genes lie just below the parabola and a minority just above it, a configuration in which the point estimates are most misleading. The correlation of the observation with the truth is estimated with the Poisson plug-in (7) on counts, each gene gets a bootstrap interval with *B* = 200 resamples, and each scenario is replicated 20 times. Table 1 shows that 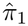 is close to the truth in all four scenarios, with a bias of at most one percentage point and a standard deviation across replicates of 3 to 5 points, and that its 95% bootstrap interval covers the truth in at least 95% of replicates. The fraction of rejections at FDR 5% is a valid but loose lower bound, as expected from the limited power of the per-gene test; it detects about a tenth of the winning genes in the near-boundary scenario. The fraction of positive point estimates is close to the truth when few genes lie near the boundary, but overstates it by 10 points in the near-boundary scenario.

**Table 1:**
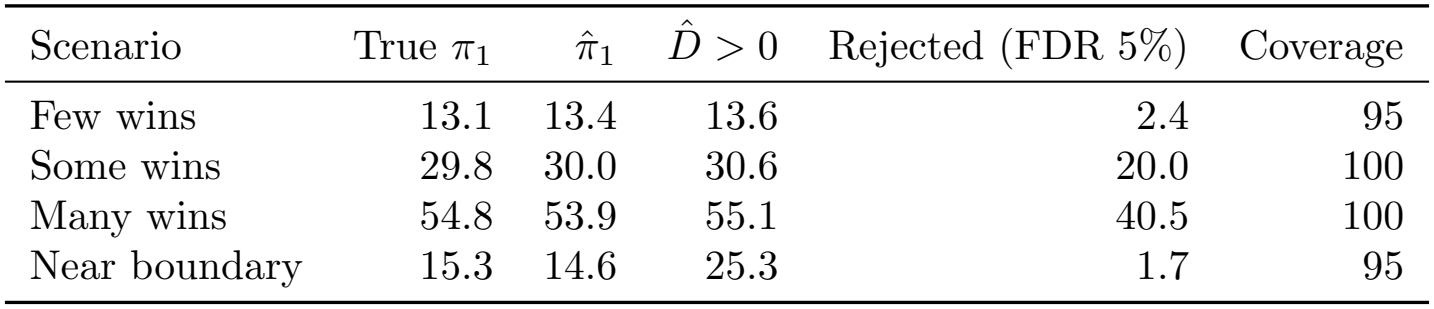
Estimating the fraction *π*_1_ of genes on which the prediction is more accurate than the measurement, in simulation (20 replicates of 400 genes, *n* = 1,000 spots). All values are means over replicates, in percent. Coverage: fraction of replicates in which the 95% bootstrap interval of 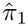 contains the true value.

| Scenario | True *π*<sub>1</sub> | $\hat{\pi}_1$ | $\hat{D} > 0$ | Rejected (FDR 5%) | Coverage |
|---|---|---|---|---|---|
| Few wins | 13.1 | 13.4 | 13.6 | 2.4 | 95 |
| Some wins | 29.8 | 30.0 | 30.6 | 20.0 | 100 |
| Many wins | 54.8 | 53.9 | 55.1 | 40.5 | 100 |
| Near boundary | 15.3 | 14.6 | 25.3 | 1.7 | 95 |

### Validation of the spotnorm estimator

We validate separately the plug-in estimator (11) proposed for per-spot total-count normalized data. For each of five per-spot depth targets *E*[*N* ] *∈ {*100, 300, 1,000, 3,000, 10,000*}*, we simulate 20 independent scenes with *n* = 2,000 spots and *G* = 50 conditionally-Poisson gene counts per spot; per-gene means are drawn from a Gamma across genes, per-spot totals are scaled to hit the target *E*[*N* ], and a multiplicative Gamma shock is applied per (spot, gene) cell so that the latent proportions 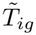 vary non-trivially across spots. For each of four focal genes (*g ∈ {*0, 1, 5, 10*}*) in each replicate, we record two quantities: the “empirical truth” 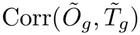, computable in the simulation because 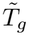 is known, and the plug-in estimate 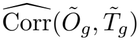 from (11), which uses only *Õ*_*g*_ and the per-spot totals *N* . Averaging over the 20 × 4 = 80 (gene, replicate) pairs at each depth, we obtain the results of Table 2. The spotnorm plug-in tracks the ground truth across two orders of magnitude of sequencing depth, with mean bias below 0.01 in absolute value at every setting and with the estimator’s variability across replicates decreasing from *±*0.08 at *E*[*N* ] = 100 to *±*0.01 at *E*[*N* ] = 10,000. As expected from (11), the estimator approaches 1 as *E*[*N* ] *→ ∞*, recovering the noise-free limit. For comparison, applying the naive Poisson plug-in (7) directly to the normalized data Õ returns 0 in all 100 (depth, replicate, gene) settings, because the sample variance of a proportion is always below its sample mean and the argument of the square root becomes negative. This is a diagnostic rather than a failure: it shows that normalized data is visibly non-Poisson to the Poisson plug-in, which correctly refuses to return a nonzero value. Applying the correct spotnorm-specific estimator is therefore essential when working with normalized data.

**Table 2:** Validation of the spotnorm plug-in estimator (11) against ground truth, across five sequencing-depth regimes. For each depth we average over 20 scenes *×* 4 genes = 80 (replicate, gene) pairs. Bias standard deviation refers to the across-replicate variability of 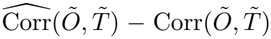. The naive Poisson plug-in returns 0 in all settings.

| *E*[*N*] | Truth Corr(*Õ*, *T̃*) | Plug-in $\widehat{\text{Corr}}(\tilde{O}, \tilde{T})$ | Bias | Bias sd |
|---|---|---|---|---|
| 100 | 0.468 | 0.475 | +0.007 | 0.078 |
| 300 | 0.650 | 0.652 | +0.002 | 0.062 |
| 1,000 | 0.837 | 0.836 | −0.001 | 0.015 |
| 3,000 | 0.922 | 0.922 | −0.001 | 0.009 |
| 10,000 | 0.968 | 0.969 | +0.001 | 0.006 |

## 6 Experimental results on real data

We now apply the procedure to real data, to show that the regime in which an in silico prediction beats the measurement is not empty in practice and to estimate how large it is. Section 6.1 describes the data, predictors and settings. We then estimate how often the prediction beats the measurement in each setting (Section 6.2), examine what determines it (Section 6.3), and identify the genes on which it does (Section 6.4).

### 6.1 Data, predictors and settings

#### Data

We use two datasets. Dataset A is the prostate adenocarcinoma task of HEST-Benchmark [12]: 23 Visium slides from two patients, 8 from patient 1 and 15 from patient 2, with 1,382 to 3,968 spots per slide after the depth filter (57,691 in total). All 23 slides come from the same study [25], so that the two patients share the tissue type and the experimental protocol; this dataset thus provides a framework to estimate how well a predictor generalizes from one patient to another within a cohort. Dataset B gathers 10 slides of other tissues and technologies, listed in Table 3. All ten were generated with 10x Genomics technologies. BRCA10X is a public 10x Genomics Visium dataset (breast cancer, fresh frozen), which we downloaded from the 10x Genomics website (see Data availability); the other nine are part of HEST-1k [12]: ZEN36, a rectal cancer Visium slide from a study of colorectal cancer subtypes [26], and eight Xenium datasets released by 10x Genomics, five with standard gene panels and three with the 5,000-gene Xenium Prime panel, whose transcripts HEST-1k aggregates into pseudo-spots.

**Table 3:** Dataset B. Spots: after the depth filter (pseudo-spots for Xenium). Genes: genes of the M-Optimus output panel with mean count at least 0.5 per spot, tested with the zero-shot predictor. Precision: median over these genes of 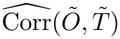 (proportion) and 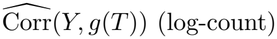. Xenium transcripts are aggregated into pseudo-spots by HEST-1k.

|  |  |  |  |  | Precision |  |
| Slide | Tissue | Technology | Spots | Genes | Proportion | Log-count |
|---|---|---|---|---|---|---|
| BRCA10X | breast | Visium | 4,810 | 1,135 | 0.33 | 0.59 |
| ZEN36 | rectum | Visium | 1,688 | 2,167 | 0.37 | 0.56 |
| TENX111 | colon | Xenium | 5,121 | 375 | 0.94 | 0.93 |
| TENX116 | pancreas | Xenium | 1,849 | 369 | 0.91 | 0.89 |
| TENX118 | lung | Xenium | 1,861 | 343 | 0.91 | 0.92 |
| TENX141 | lung | Xenium | 3,078 | 464 | 0.89 | 0.93 |
| TENX95 | breast | Xenium | 7,586 | 265 | 0.96 | 0.94 |
| TENX157 | prostate | Xenium 5K | 3,626 | 3,169 | 0.53 | 0.76 |
| TENX143 | lymph node | Xenium 5K | 3,168 | 3,727 | 0.54 | 0.87 |
| TENX158 | skin | Xenium 5K | 1,565 | 3,633 | 0.69 | 0.90 |

### Predictors

We test two predictors built on the M-Optimus foundation model [27], run with the Bioptimus SDK version 1.5 and applied to the H&E tile centred on each spot. Seven of the eight images of patient 1, scanned at 0.57–0.69 *µ*m per pixel, were resampled to the 0.5 *µ*m per pixel the model expects.

- *Ridge*. Following the HEST-Benchmark recipe [12], the 1,536-dimensional embeddings are reduced to 256 principal components fitted on the training spots, and a ridge regression is fitted per gene. The regularization parameter is chosen per gene by cross-validation on the training data only, on a logarithmic grid: by leave-one-slide-out cross-validation over the slides of the training patient in the cross-patient setting (grid 10^*−*1^ to 10^8^), and by efficient leave-one-out cross-validation over the training spots in the within-slide setting (grid 10^*−*1^ to 10^5^). Two predictors are fitted, with targets log(1 + *O*) and *O/N*, for the log-count and proportion scales.
- *Zero-shot*. The model’s own output predicts the expression of 6,002 genes, without any training on the data at hand. It returns a continuous estimate on the count scale. We use log(1 + output) as the prediction on the log-count scale, and the output divided by its total over the 6,002 genes of the spot on the proportion scale. Only genes of this output panel can be tested.

### Settings

*Cross-patient* (dataset A): following the benchmark’s official split, the ridge predictor is trained on all slides of one patient and evaluated on every slide of the other, so that no spot, slide or patient used for training is ever used for testing. *Zero-shot* (datasets A and B): the output of M-Optimus is used as is. *Within-slide* (three slides, as an illustration): each slide is cut into a 4 *×* 4 grid of contiguous blocks with similar spot counts, the blocks are assigned to 5 folds, and each fold is predicted by a ridge model trained on the other folds after removing training spots within 1.5 spot spacings of any test spot (neighbouring tiles overlap). Every spot thus receives a prediction from a model that has seen neither the spot nor its immediate neighbours, and the conditional independence *O⊥⊥ P*| *T* holds as long as the measurement noise of a test spot is independent of the counts of training spots further away.

### Protocol

Throughout, the procedure of Section 4 is applied with the safeguards of Section 4.6: both axes on the same scale, spots with *N*_*i*_ *<* 0.1 *×* median(*N*) removed, genes with a mean count of at least 0.5 per spot after this filter (41,651 (slide, gene) pairs on dataset A and 22,553 on dataset B, of which 13,244 and 15,647 are in the M-Optimus output panel and can be tested with the zero-shot predictor), *B* = 1,000 pairs-bootstrap resamples per gene, and Benjamini–Hochberg correction at FDR 5% within each slide. We report two percentages, which answer different questions. The first, our main quantity, is the estimated fraction 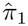 of tested (slide, gene) pairs on which the prediction is more accurate than the measurement, whether or not this can be shown for any individual pair (Section 4.5). The second is the percentage of tested pairs on which the prediction is *significantly* more accurate: pairs rejected by the per-gene test at FDR 5% and lying on or below the diagonal. These pairs can be named with confidence, since on average at most 5% of them are false discoveries; but a pair on which the prediction is only slightly more accurate is rarely rejected, so this percentage is a conservative lower bound on *π*_1_, often several times smaller. Throughout, “estimated” refers to 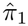, and “significant” or “rejected” to the second percentage. On the proportion scale, 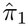 is computed on the pairs with 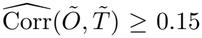 below, the spotnorm estimate is unreliable and often truncated to zero, so that any positive correlation of the prediction yields 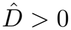 by construction.

### 6.2 How often does the prediction beat the measurement?

Table 4 and Figure 3 summarize the estimated fraction 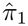 of tested pairs on which the prediction is more accurate than the measurement, in every setting, together with the percentage of pairs on which it is significantly more accurate.

**Figure 2:**
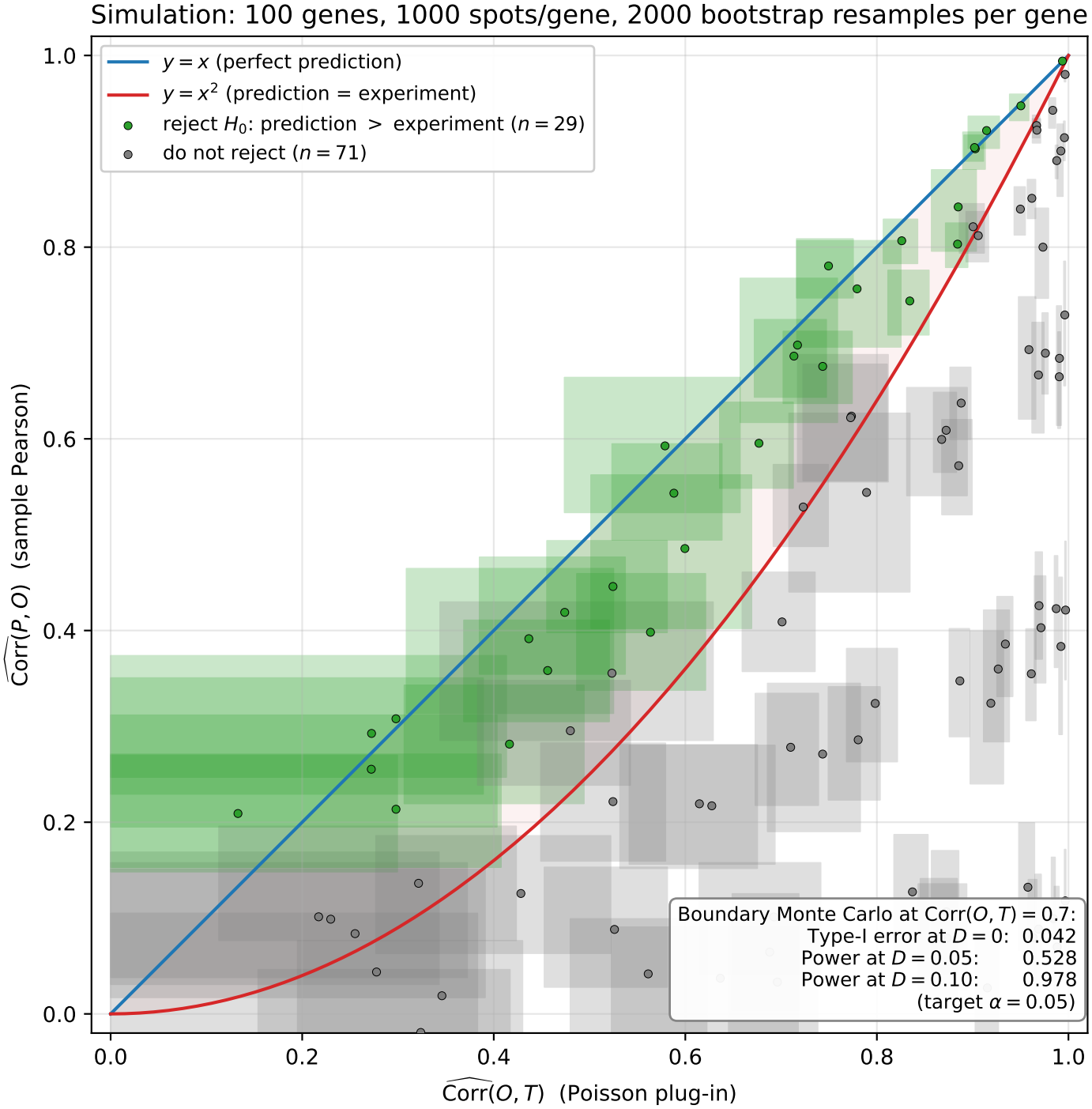
Simulation study with *G* = 100 genes and *n* = 1000 spots per gene. Each gene contributes one shaded rectangle (its 95% bootstrap CI for (Corr(*O, T*), Corr(*P, O*))) and one point estimate. Genes for which the test rejects the null *prediction ≤ experiment* are shown in green, the others in grey. The diagonal *y* = *x* and the parabola *y* = *x*^2^ delimit the regimes of Theorem 1: between them the prediction is more accurate than the observation, below the parabola the observation is more accurate. The annotation reports the empirical Type-I error and power of the test, estimated separately by Monte Carlo at the boundary *D* = 0 and at small positive effects *D ∈ {*0.05, 0.10*}*, all with Corr(*O, T*) = 0.7.

**Figure 3:**
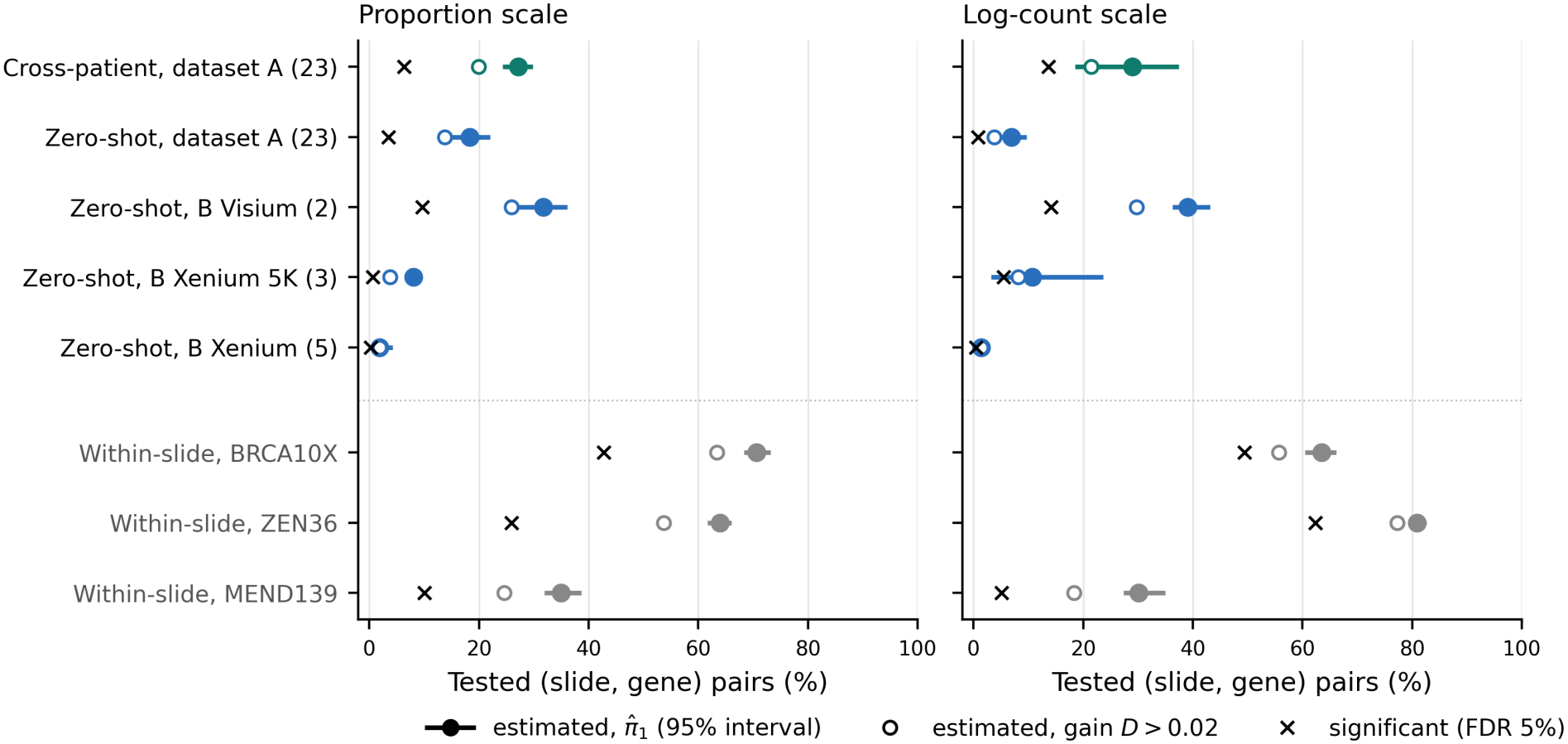
Estimated fraction of tested (slide, gene) pairs on which the prediction is more accurate than the measurement, by setting (number of slides in parentheses). Filled dots and lines: 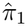 and its 95% interval (Section 4.5; resampling slides, or genes for single slides). Open dots: estimated fraction with a gain *D >* 0.02. Crosses: percentage of pairs on which the prediction is significantly more accurate (rejected at FDR 5% and on or below the diagonal). Proportion scale on pairs with 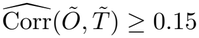. Below the dotted line, within-slide prediction on three slides, shown as an illustration.

**Table 4:** Estimated fraction 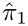 of tested (slide, gene) pairs on which the prediction is more accurate than the measurement (95% interval from resampling slides), and percentage on which it is significantly more accurate (Sig.: rejected at FDR 5% and on or below the diagonal). Pairs: tested on the log-count scale; the proportion scale uses the subset with 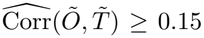 (in parentheses). Ridge, panel: the cross-patient ridge predictor on the pairs tested with the zero-shot predictor.

|  |  |  | Proportion |  | Log-count |  |
| Setting | Data | Pairs | π̂<sub>1</sub> (%) | Sig. (%) | π̂<sub>1</sub> (%) | Sig. (%) |
|---|---|---|---|---|---|---|
| Cross-patient | A | 41,651 (37,518) | 27.2 (24.3–29.8) | 6.3 | 29.0 (18.5–37.5) | 13.6 |
| Ridge, panel | A | 13,244 (12,095) | 27.8 (24.8–32.3) | 7.2 | 28.6 (17.0–42.2) | 13.6 |
| Zero-shot | A | 13,244 (12,095) | 18.3 (14.7–22.0) | 3.5 | 7.0 (3.1–9.7) | 0.8 |
| Zero-shot | B, Visium | 3,302 (3,035) | 31.7 (26.3–36.1) | 9.7 | 39.1 (36.3–43.1) | 14.1 |
| Zero-shot | B, Xenium 5K | 10,529 (10,492) | 8.1 (7.3–8.9) | 0.7 | 10.7 (3.3–23.7) | 5.5 |
| Zero-shot | B, Xenium | 1,816 (1,815) | 1.9 (0.5–4.2) | 0.3 | 1.4 (0.4–2.7) | 0.5 |

#### Cross-patient prediction

On dataset A, we estimate that the ridge predictor trained on the other patient is more accurate than the measurement for 27% of tested pairs on the proportion scale (95% interval 24– 30%) and 29% on the log-count scale (19–38%). Restricting to gains larger than 0.02 on the scale of *D*, the estimates are 20% and 22%. The per-gene test finds the prediction significantly more accurate for 2,374 pairs (6.3%) on the proportion scale, on all 23 slides, and 5,683 pairs (13.6%) on the log-count scale, on 18 slides. Figure 4 shows the corresponding regime plots: the significant pairs lie between the parabola and the diagonal, mostly at moderate precision of the measurement. The few rejected pairs above the diagonal, which Theorem 1 forbids (45 on the proportion scale, 1 on the log-count scale), all lie at low precision, where the precision estimators are least reliable; they are excluded from all counts. The fraction of wins varies widely between slides, especially on the log-count scale, where four slides account for most of the significant pairs (Figure 9 in the appendix); this is the source of the wide interval on that scale.

**Figure 4:**
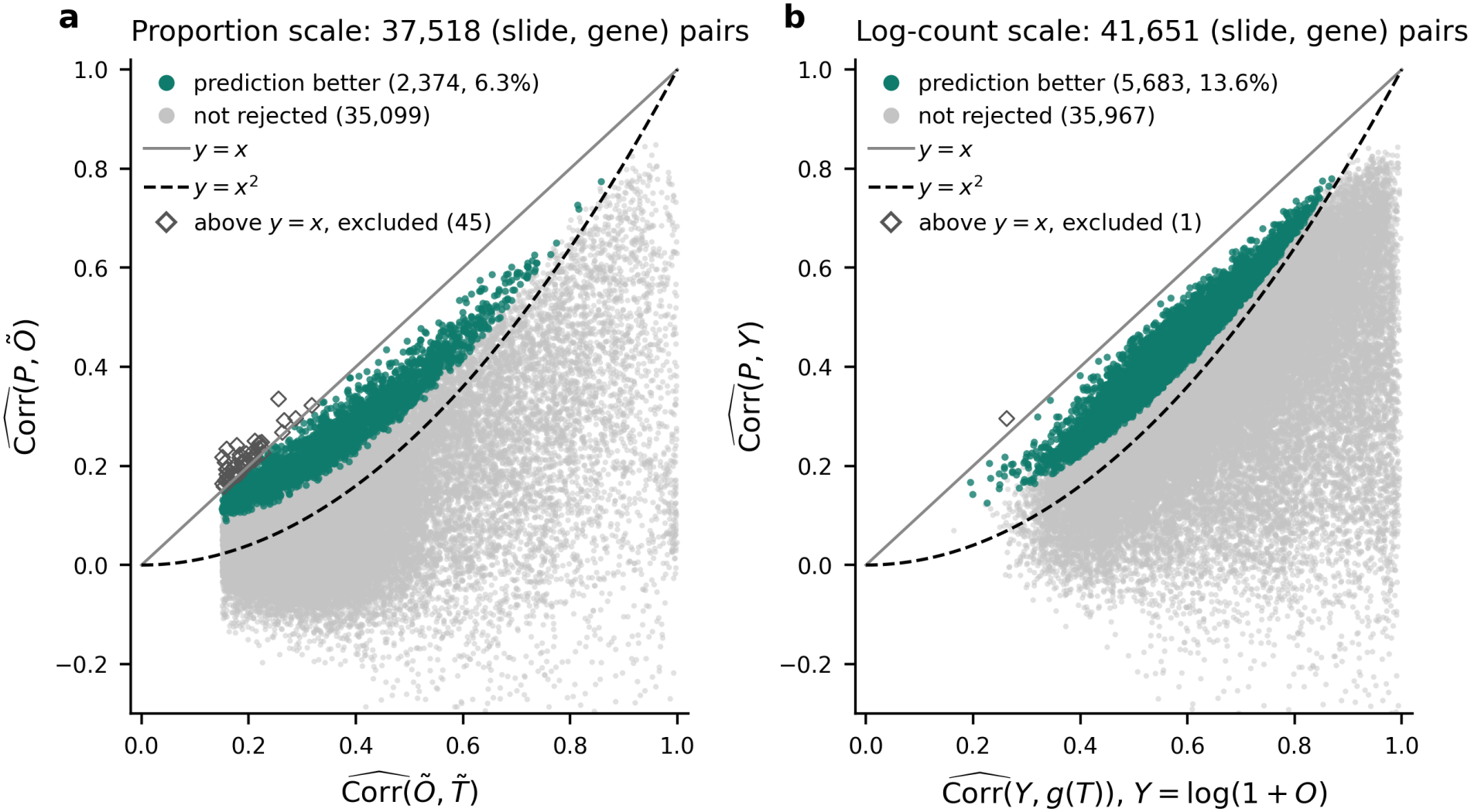
Cross-patient prediction on the 23 prostate Visium slides of dataset A. The predictor is a ridge regression on M-Optimus embeddings of the H&E tile centred on each spot, trained on the other patient’s slides. (a) Proportion scale: 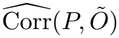 against 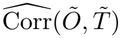, on the 37,518 pairs with 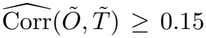. (b) Log-count scale: 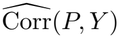 against 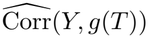 with *Y* = log(1 + *O*), on all 41,651 pairs. Green: rejected at FDR 5% and on or below the diagonal. Open diamonds: rejected but above the diagonal, which Theorem 1 forbids; these are excluded. The solid line *y* = *x* is attained by a perfect predictor; between it and the dashed parabola *y* = *x*^2^ the prediction is more accurate than the observation.

#### Zero-shot prediction

The zero-shot predictor is used as is, without being fitted to any of these data, and can only be tested on the genes of the M-Optimus output panel. On dataset A, we estimate that it is more accurate than the measurement for 18% of these pairs on the proportion scale (15–22%) and 7% on the log-count scale (3–10%), against 28% and 29% for the ridge predictor on the same pairs (Table 4). Many of the zero-shot gains are small: with *D >* 0.02, the estimates fall to 14% and 4%, and only 3.5% and 0.8% of pairs are significant. On the two Visium slides of dataset B, the zero-shot predictor fares better than on prostate: we estimate that it beats the measurement for 32% of tested genes on the proportion scale and 39% on the log-count scale. On the more precise Xenium measurements, it does so for an estimated 8% of tested genes with the 5,000-gene panel and 2% with standard panels, on the proportion scale (Section 6.3). The regime plots of the zero-shot predictor are shown in the appendix (Figures 10 and 11).

#### Within-slide prediction

A common alternative use of in silico prediction is *spatial imputation*: a slide is partly measured, and expression is predicted in other regions of the same tissue from its H&E image. We illustrate this setting on three slides (Section 6.1). On the proportion scale, we estimate that the prediction is more accurate than the measurement for 71% of tested genes on the breast slide (95% interval 68–73%), 64% on the rectal slide (62–66%) and 35% on the prostate slide MEND139 (32–39%), and on the log-count scale for 64% (61–66%), 81% (80–83%) and 30% (27–35%) (Figure 3; regime plots in Figure 12 of the appendix). With a single slide, these intervals can only be obtained by resampling genes, which treats genes as independent; since genes measured on the same spots are correlated, the true uncertainty is larger than these intervals suggest. This suggests that experimental designs that measure only part of a tissue section, such as adaptive selection of the regions to profile or protocols that trade sequencing depth for area, could rely on in silico prediction trained within the slide to complete, and even denoise, the measurement elsewhere.

### 6.3 What determines how often the prediction wins?

#### The precision of the measurement

By Theorem 1, a prediction beats the measurement only if Corr(*P, O*) *>* Corr(*O, T*)^2^: the more precise the measurement, the higher the bar. Within a slide, precision grows with the expression level of the gene, and the wins concentrate on weakly expressed genes (Figure 5). On dataset A, the estimated fraction for the cross-patient predictor falls on the log-count scale from 42% for genes with 0.5 to 1 count per spot on average to 22%, 5% and 0% for 1–2, 2–5 and more than 5 counts; on the proportion scale it stays near 30% up to 5 counts and drops to 6% above. The zero-shot predictor follows the same pattern at a lower level. Highly expressed markers of prostate epithelium such as KLK3, ACPP and MSMB are measured precisely, and none of them is among the genes on which the prediction wins across slides (below).

**Figure 5:**
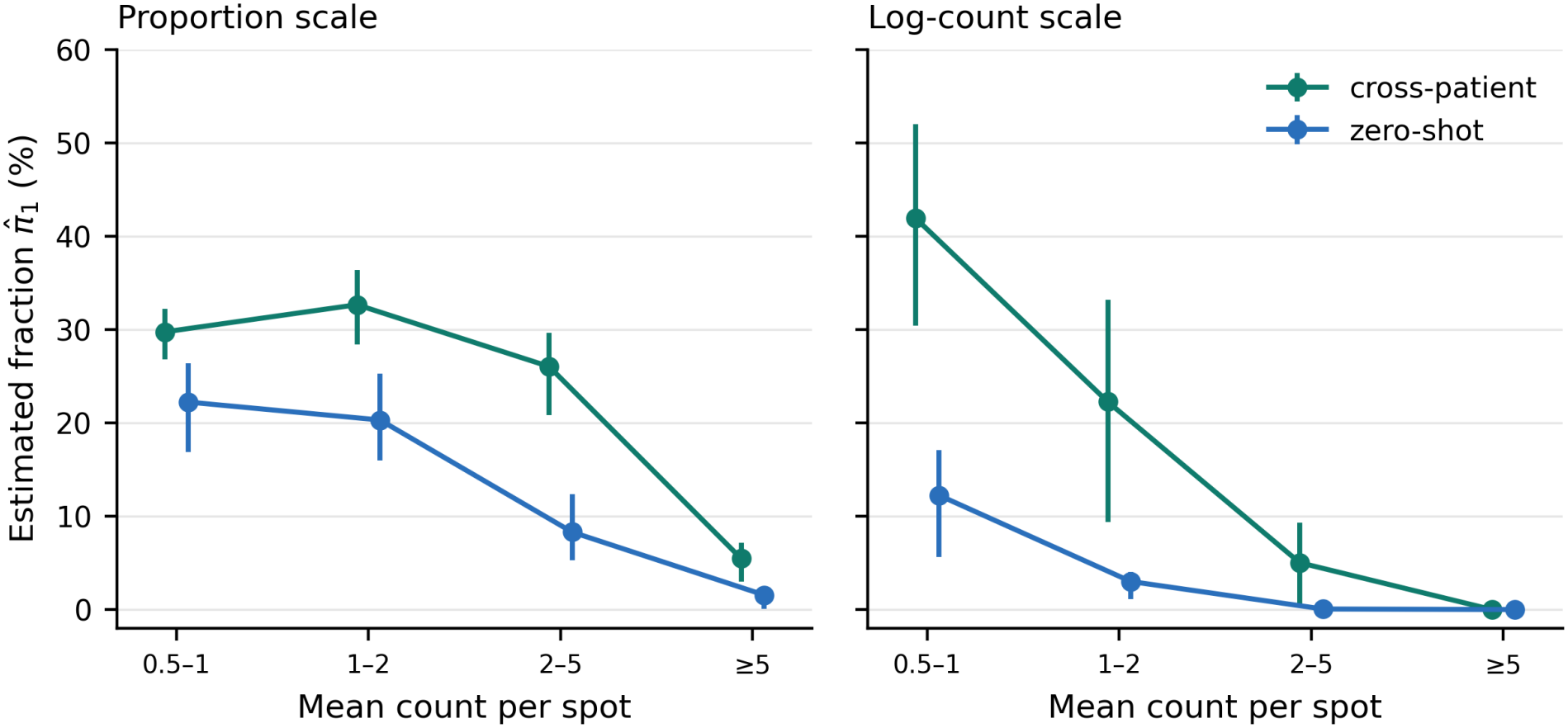
Estimated fraction 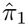 of pairs on which the prediction is more accurate than the measurement, by mean count per spot of the gene on the slide, on dataset A (95% intervals from resampling slides). Cross-patient: ridge predictor, all tested genes; zero-shot: M-Optimus output panel. Proportion scale on pairs with 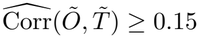.

Across technologies, the Xenium slides of dataset B make the same point with a single predictor (Figure 6). A standard Xenium pseudo-spot measures its genes with a median precision of 0.89 to 0.96, against 0.29 to 0.49 for a Visium spot on the proportion scale, and we estimate that the zero-shot predictor beats it for 2% of genes or less on either scale (6% at most on a single slide). This is not because the prediction is poorer there: its mean correlation with the measurement is higher than on Visium (0.42 to 0.54 on the log-count scale, against 0.23 on the prostate Visium slides and 0.30 on the rectal and breast ones). It is because the bar Corr(*O, T*)^2^ is much higher. The Xenium 5K slides sit in between, with a median precision of 0.53 to 0.69 on the proportion scale and an estimated 8% of wins. Since Xenium pseudo-spots are not defined exactly like Visium spots, the comparison mixes the effect of the chemistry with that of the spot size; it nevertheless shows the criterion behaving as the theory predicts.

**Figure 6:**
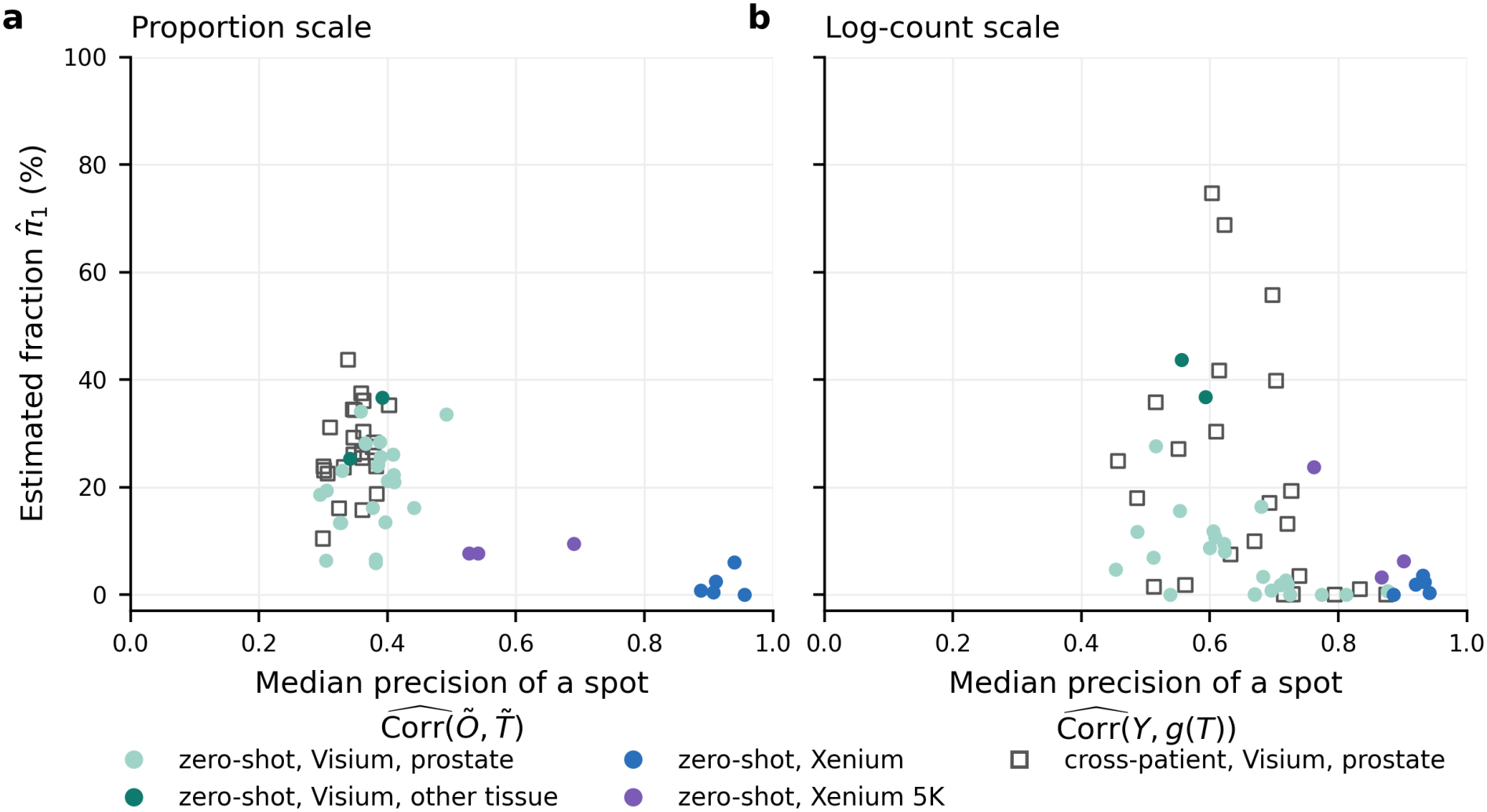
Estimated fraction 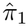 per slide against the median precision of a spot over the tested genes. Circles: zero-shot M-Optimus on the 33 slides of datasets A and B, by technology; open squares: cross-patient ridge on the 23 slides of dataset A. Point estimates; proportion scale on pairs with 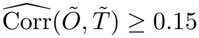.

#### The predictor and its training data

At equal measurement precision, a better predictor wins more often, and the quality of a predictor depends largely on how close its training data are to the test data. The three settings differ precisely in this respect. All three rely on the same foundation model: the ridge predictors are trained on M-Optimus embeddings, and the zero-shot predictor is M-Optimus’s own output. What changes is the spatial transcriptomics data used to adapt the model to the measurement. A predictor trained on other regions of the same slide learns from the same tissue section, processed and sequenced in the same run; it reaches an estimated 35 to 71% of wins on the three slides where we tried it. A predictor trained on another patient of the same study learns from the same tissue type, profiled with the same protocol and quantified with the same pipeline; it reaches 28% on dataset A. Both are bespoke models, which can only be built when measurements of the same kind are available for training, and which capture study-specific features of the measurement, such as the capture efficiency of each gene under a given protocol. The zero-shot predictor, by contrast, uses no spatial transcriptomics data from the study, the tissue or the technology at hand, and can be applied to any H&E slide, including archived slides for which no measurement exists. That it is less accurate than bespoke predictors is therefore expected; that it nevertheless beats the measurement for an estimated 18% of genes on prostate (against 28% for the ridge predictor on the same pairs) and 32% on breast and rectal tissue, without any adaptation, is the more notable result. Its fraction of wins also varies with the tissue, which suggests that light adaptation to a new study, with a small amount of measured data, could narrow the gap with bespoke predictors.

#### Spot depth, on the log-count scale

On the log-count scale, the truth *g*(*T*) includes everything that makes a spot capture more or fewer transcripts overall, such as cellularity or capture efficiency, so a predictor can beat the measurement partly by predicting the total depth of each spot rather than the expression of a specific gene. To measure this, we compute for each gene the partial correlation between the prediction and log(1+*O*) after regressing out the logarithm of the spot total *N*_*i*_ from both. On dataset A, log(1+*O*) correlates with log *N* at 0.46 on average per slide (0.32 to 0.63), and removing depth lowers the mean correlation per slide from 0.23 to 0.09 for the zero-shot predictor and from 0.32 to 0.14 for the ridge predictor. The effect is extreme on slide MEND156, whose spot totals vary unusually widely: there, the zero-shot correlation drops from 0.31 to 0.03 (ridge: 0.31 to 0.12), so that its 64 significant log-scale pairs, more than half of the 110 of the zero-shot predictor, reflect depth rather than gene-specific expression. The same holds on the Xenium 5K slide TENX157 (0.46 to 0.14), the source of the wide log-count interval of that group in Table 4, whereas on the standard Xenium slide TENX141, whose panel consists of cell-type markers, the correlation largely survives (0.54 to 0.42). These wins are not errors: on the log-count scale the truth does include depth. But the proportion scale, which divides depth out, is the appropriate one to judge whether a predictor captures the expression of individual genes, which is why we report it first.

### 6.4 Which genes?

#### Significant genes

The per-gene test names the pairs on which the prediction is significantly more accurate than the measurement, with control of the false discovery rate within each slide; their numbers are given in Table 4. Figure 7 shows two genes on which the cross-patient prediction is significantly more accurate on slide MEND151, the epithelial marker EPCAM and the prostate transcription factor FOXA1. Both are measured at about one count per spot on average (mean 1.12 and 0.96), and more than half of the spots have a count of zero (52% and 55%). The observed map is accordingly speckled, whereas the prediction, trained on the other patient, outlines the same regions as a map in which each spot is averaged with its neighbours. For EPCAM, 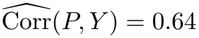 and 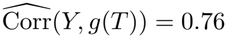, so that 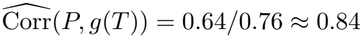 exceeds 0.76; for FOXA1, 0.59*/*0.73≈ 0.80 exceeds 0.73. Both genes are also flagged on the proportion scale; on the same slide, the epithelial adhesion gene CDH1 is flagged on both scales as well.

**Figure 7:**
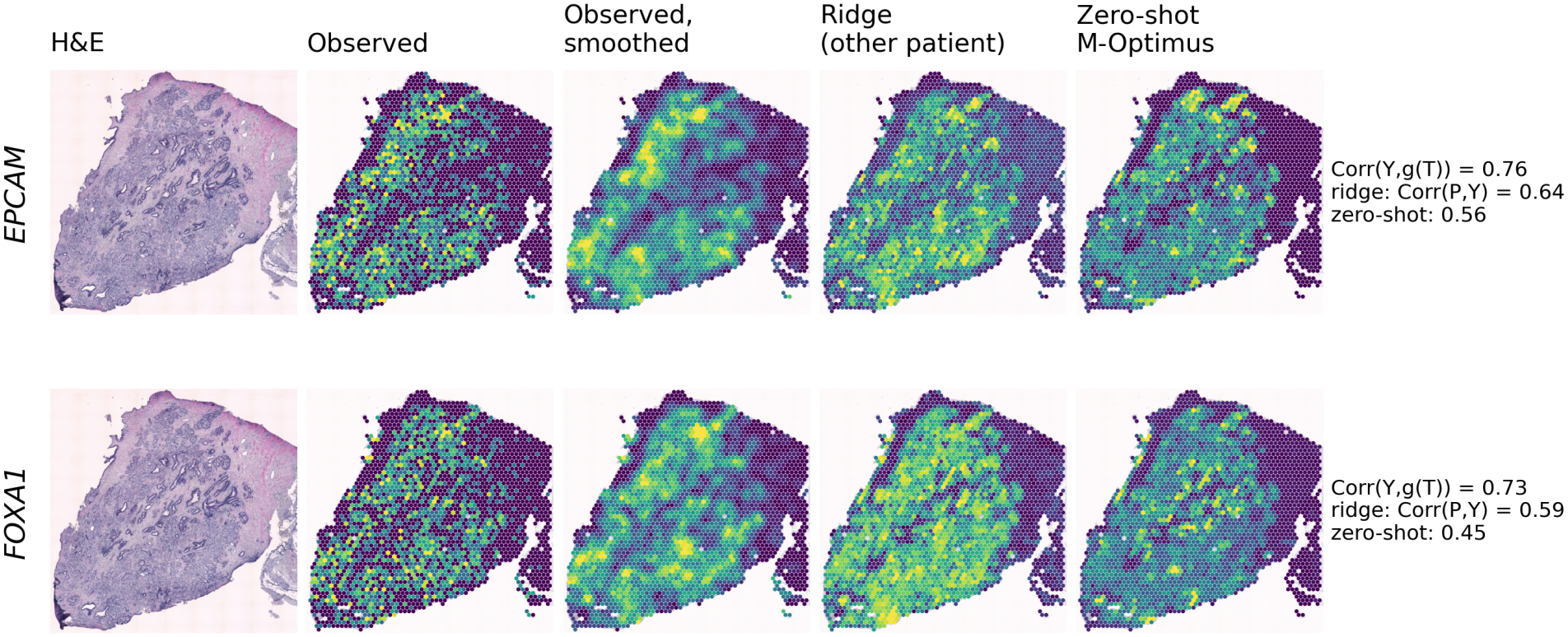
Two genes for which the ridge prediction is more accurate than the measurement on slide MEND151 (patient 2). From left to right: the H&E image; the observed log(1 +count) per spot; the same averaged over each spot and its adjacent spots, shown only as a visual reference for the underlying pattern; the prediction of the ridge model trained on patient 1; the zero-shot prediction of M-Optimus, log(1 +output) (Section 6.2). Colour scales are set per panel. Right: precision of the measurement and correlation of each predictor with it, on the log-count scale. Both genes are rejected at FDR 5% on both scales for the ridge predictor, and on neither scale for the zero-shot predictor.

#### Genes that win across slides

A gene significant on one slide may not be on another, and with 23 slides the per-slide lists are noisy. To find genes on which the prediction is consistently more accurate, we combine the estimates of each gene across the slides of dataset A on which it is tested, by the inverse-variance weighted mean of 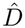 with the bootstrap standard errors, test whether the combined *D* is positive, and control the false discovery rate at 5% over genes, restricting to genes tested on at least 5 slides. For the cross-patient predictor, 518 of 2,784 genes are significant on the proportion scale and 438 of 3,007 on the log-count scale; for the zero-shot predictor, 66 of 929 on the proportion scale, 63 of which are also significant for the cross-patient predictor, and none on the log-count scale. On the proportion scale, the most significant genes for the cross-patient predictor include markers of smooth muscle and stroma (LMOD1, FLNC, PGM5, PPP1R14A) and of epithelium (RAB25, and further down EPCAM, FOXA1, CDH1, KRT18): genes whose spatial pattern follows the tissue compartments visible on the H&E image. Table 5 in the appendix lists the top genes.

**Table 5:** The 20 most significant genes on which the cross-patient prediction is more accurate than the measurement across the slides of dataset A (Section 6.4), on each scale. Slides: number of slides on which the gene is tested; 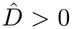: number of them on which the estimate is positive; 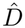: inverse-variance weighted mean across slides.

| Proportion scale |  |  |  | Log-count scale |  |  |  |
| Gene | Slides | $\hat{D} > 0$ | $\hat{D}$ | Gene | Slides | $\hat{D} > 0$ | $\hat{D}$ |
|---|---|---|---|---|---|---|---|
| COX7A1 | 17 | 17 | 0.115 | RBM5 | 11 | 10 | 0.097 |
| ILK | 17 | 17 | 0.127 | STAT6 | 11 | 10 | 0.087 |
| PPP1R14A | 14 | 13 | 0.121 | STXBP2 | 10 | 9 | 0.080 |
| ATP6V1G1 | 19 | 16 | 0.082 | EPS8L2 | 6 | 6 | 0.113 |
| PGM5 | 14 | 14 | 0.112 | SGSM2 | 5 | 5 | 0.116 |
| LMOD1 | 12 | 12 | 0.118 | CCNL2 | 12 | 11 | 0.072 |
| SPCS1 | 19 | 19 | 0.099 | CDK5RAP3 | 14 | 13 | 0.065 |
| EIF4A1 | 18 | 14 | 0.102 | LUC7L2 | 7 | 7 | 0.099 |
| FLNC | 13 | 12 | 0.111 | MLLT6 | 9 | 9 | 0.088 |
| RAB25 | 9 | 8 | 0.123 | CTTN | 13 | 11 | 0.061 |
| PTPRF | 17 | 14 | 0.092 | RGL2 | 9 | 8 | 0.069 |
| MXRA7 | 14 | 14 | 0.110 | CDC16 | 6 | 6 | 0.095 |
| RRAS | 17 | 15 | 0.105 | WDR6 | 12 | 9 | 0.060 |
| CREB3L4 | 15 | 11 | 0.085 | AP3D1 | 9 | 7 | 0.071 |
| TLN1 | 16 | 15 | 0.107 | ANKRD10 | 6 | 6 | 0.084 |
| ATP6AP1 | 16 | 14 | 0.082 | ARRDC1 | 10 | 8 | 0.065 |
| LAMTOR5 | 16 | 15 | 0.096 | DNAJB6 | 6 | 6 | 0.095 |
| COX5A | 17 | 14 | 0.085 | SLC9A3R2 | 12 | 9 | 0.060 |
| PDLIM7 | 14 | 13 | 0.097 | LARP1 | 7 | 6 | 0.082 |
| ACLY | 14 | 9 | 0.096 | ILF3 | 15 | 12 | 0.054 |

#### Validation on held-out counts

We apply the check of Section 4.6 to the 23 slides: counts are split into two halves by binomial thinning, the test is run on the first half, and flagged pairs are checked on the second half with inequality (12). Run at half depth, the test flags 9,888 pairs (23.7%) on the log-count scale and 3,051 (7.3%) on the proportion scale, more than at full depth (5,683 and 2,450), as expected since a noisier measurement is easier to beat (Figure 8c). Among these flagged pairs, the prediction is more correlated with the held-out half than the first half is for 98.8% on the log-count scale and 96.0% on the proportion scale; among the pairs not rejected, it is so for only 35.5% and 42.2% (Figure 8a). The test therefore selects pairs on which the prediction is confirmed on independent counts, by a criterion that uses only correlations between observed quantities. The same holds for the zero-shot predictor (Figure 8b): run on half of the counts, the test flags 603 pairs (4.6%) on the proportion scale and 535 (4.0%) on the log-count scale, of which 95.9% and 97.2% are confirmed on the held-out half, against 31.3% and 21.0% of the pairs not rejected.

**Figure 8:**
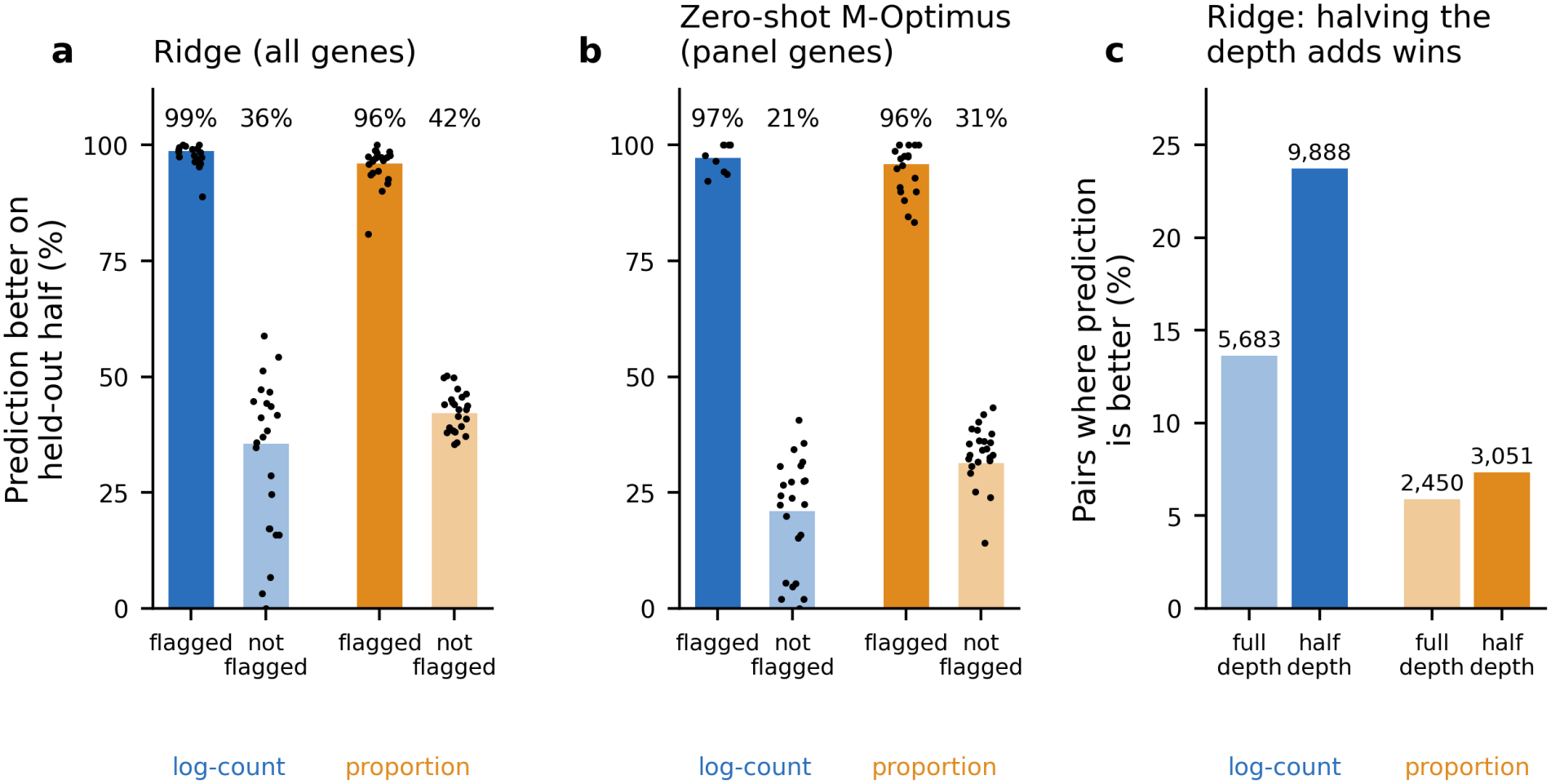
Count-splitting validation on the 23 prostate slides. Counts are split into two independent halves by binomial thinning; the test is run on the first half and checked on the second. (a,b) Percentage of pairs for which the prediction is more correlated with the held-out half than the first half is (inequality (12)), among pairs flagged by the test on the first half and among pairs not rejected, for the ridge predictor (41,651 pairs) and the zero-shot predictor (13,244 pairs on the M-Optimus gene panel). Dots: slides with at least 5 pairs in the group. (c) Percentage of pairs flagged for the ridge predictor at full depth and at half depth (numbers on bars: counts of pairs).

**Figure 9:**
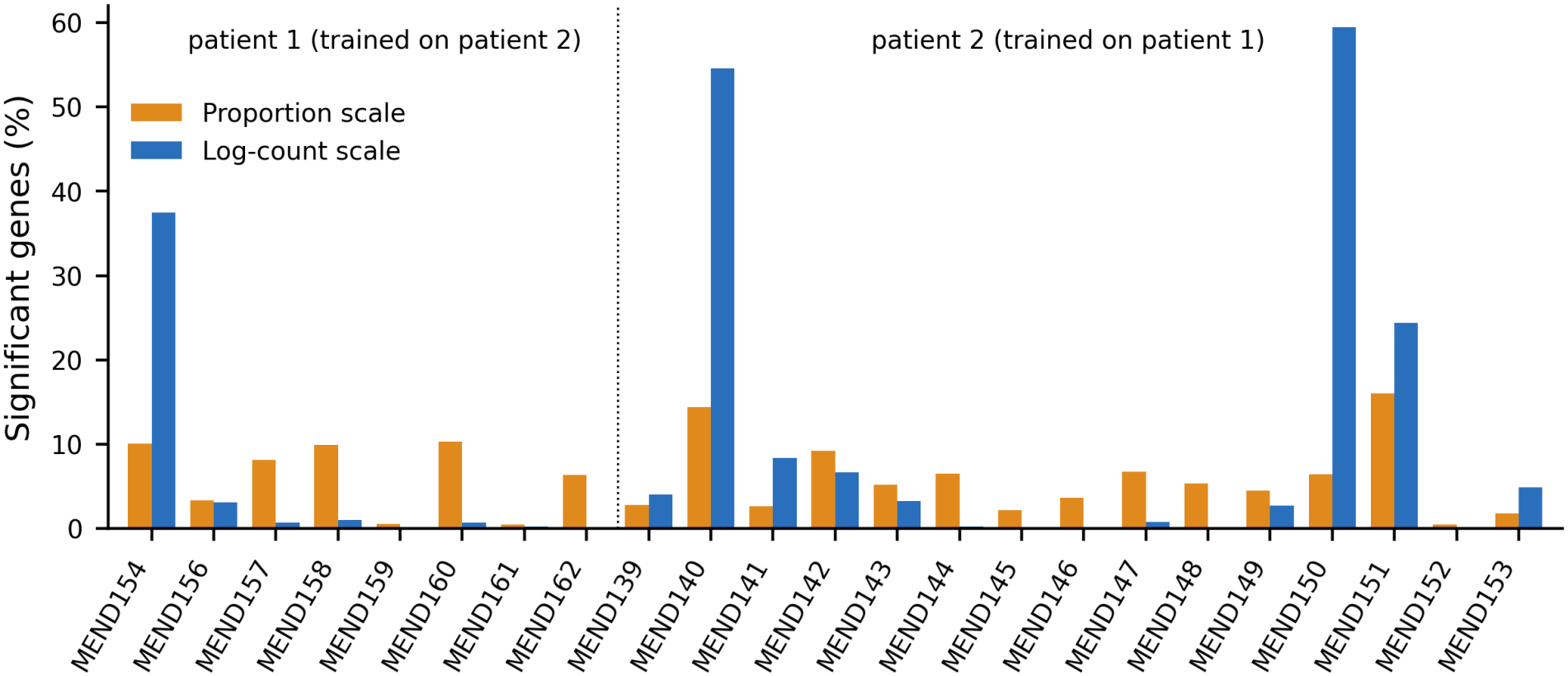
Cross-patient prediction on dataset A: percentage of tested genes on which the prediction is significantly more accurate than the measurement (rejected at FDR 5% and on or below the diagonal), per slide, on each scale (all tested genes).

**Figure 10:**
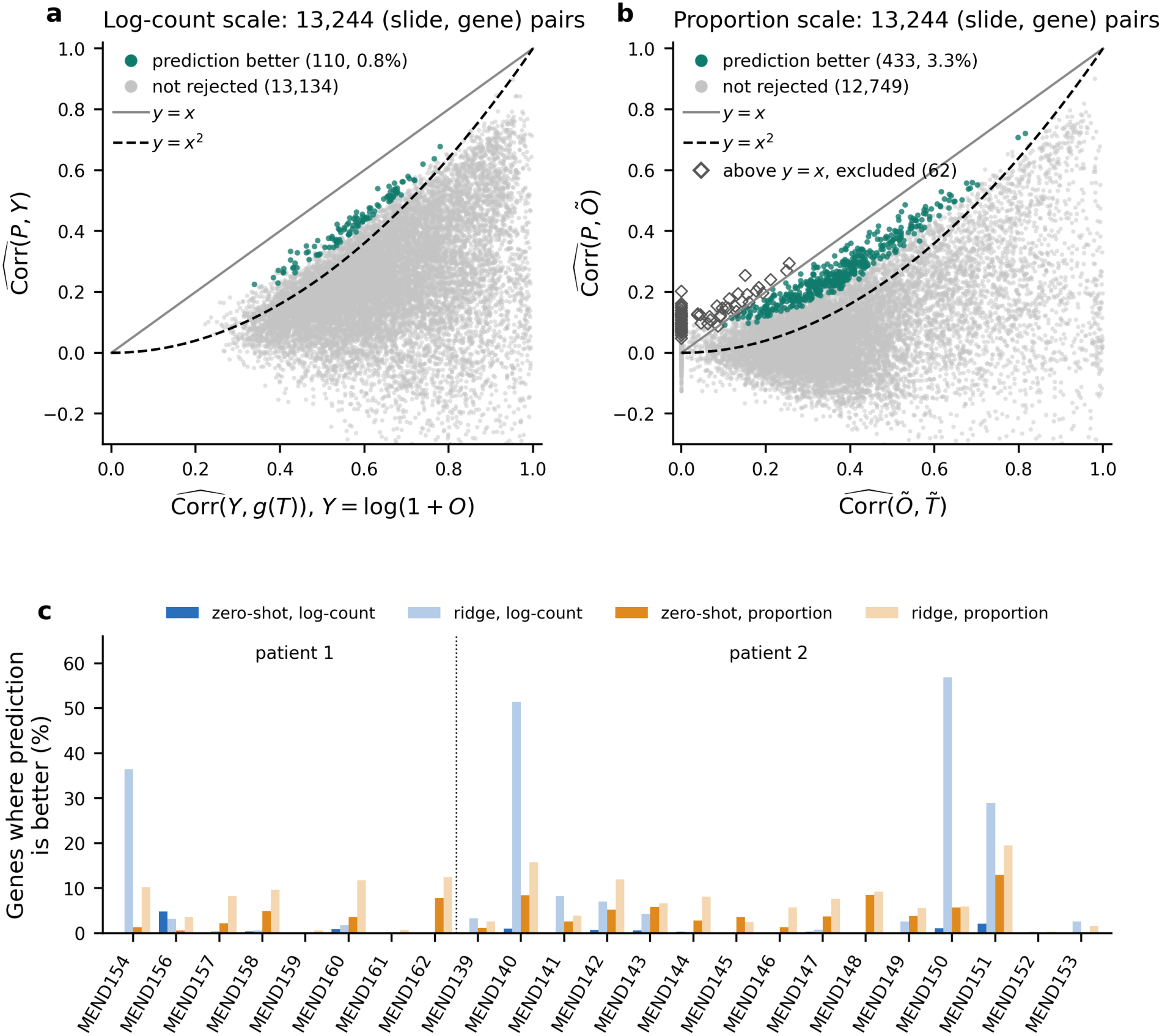
Zero-shot prediction by M-Optimus on the 23 prostate slides (13,244 (slide, gene) pairs on the model’s output gene panel). (a,b) As in Figure 4a,b, for the zero-shot predictor. (c) Percentage of tested genes on which the prediction is significantly better than the measurement, per slide, for the zero-shot and ridge predictors on the same genes.

**Figure 11:**
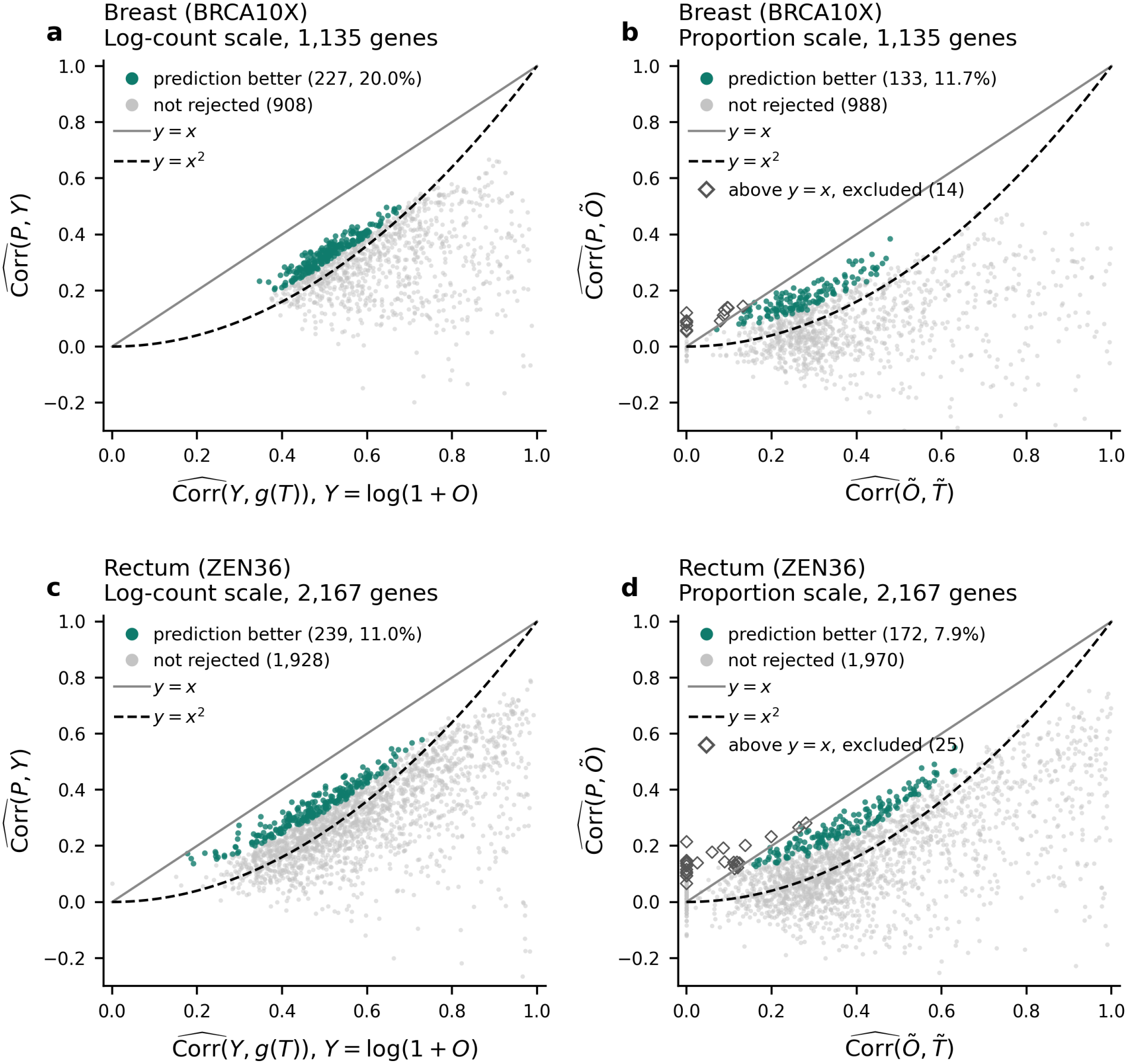
Zero-shot prediction by M-Optimus on the breast (BRCA10X, a,b) and rectal (ZEN36, c,d) Visium slides, on the log-count (a,c) and proportion (b,d) scales, for the genes of the model’s output panel with mean count at least 0.5 per spot. Axes, colours and lines as in Figure 4.

**Figure 12:**
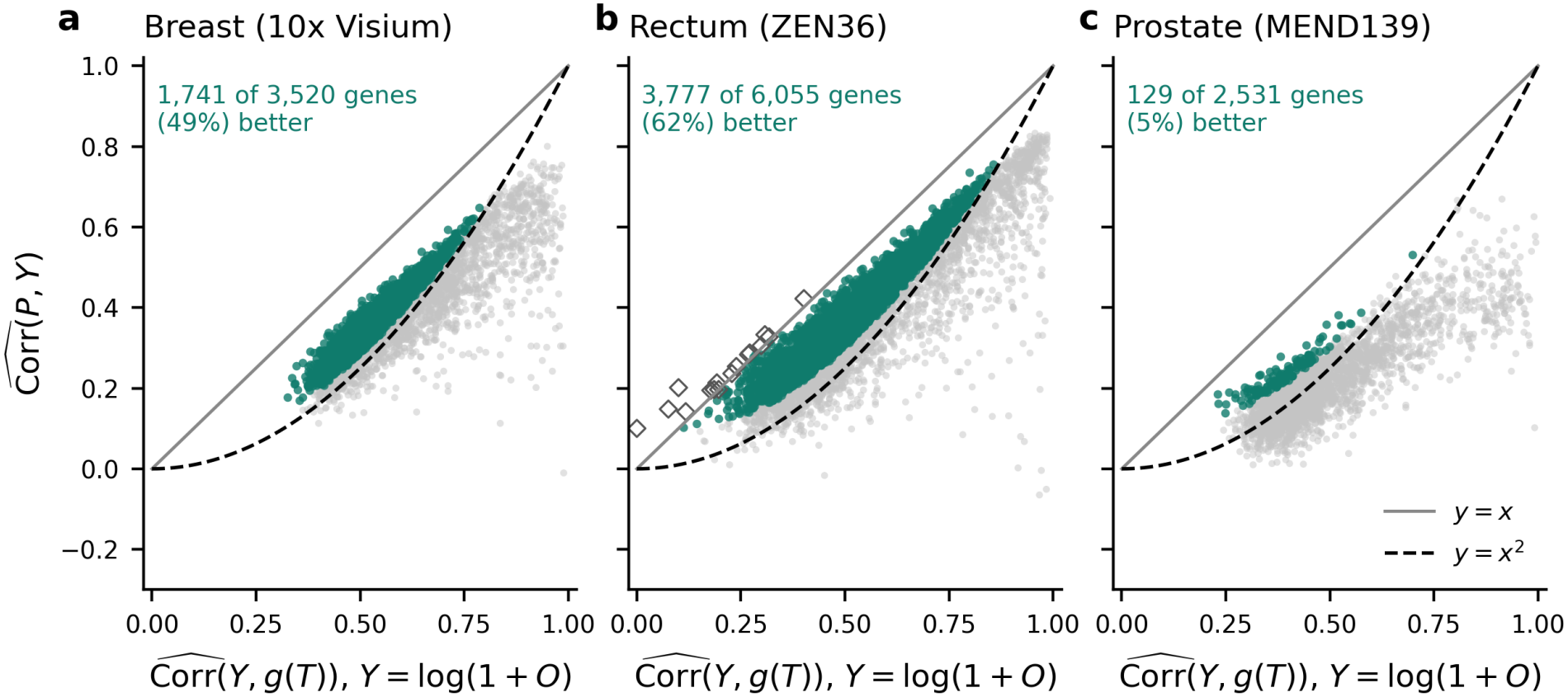
Prediction from other regions of the same slide, on the log-count scale (ridge on M-Optimus embeddings, spatial-block cross-validation; Section 6.1). Green: rejected at FDR 5% and on or below the diagonal; open diamonds: rejected but above the diagonal (excluded). (a) 10x Genomics breast cancer slide (4,810 spots, 3,520 genes). (b) Rectal cancer slide ZEN36 (1,688 spots, 6,055 genes). (c) Prostate slide MEND139 (3,738 spots, 2,531 genes).

## 7 Discussion

Spatial transcriptomics measurements are noisy enough that an in silico prediction can be closer to the truth than the measurement itself, and Theorem 1 turns this possibility into a criterion that can be tested from observed data. On real data, the regime in which prediction beats observation is common. With a predictor that never saw the test patient, we estimate that an H&E-based prediction is more accurate than the Visium measurement for 27% of tested (slide, gene) pairs on the proportion scale and 29% on the log-count scale; a test validated on held-out counts names 6% and 14% of pairs individually, and 518 genes on which the prediction wins consistently across slides. A foundation model used zero-shot, without any training on these data, beats the measurement for an estimated 18% of genes on prostate and 32% on rectal and breast tissue (proportion scale), and still 8% and 2% on the far more precise Xenium 5K and standard Xenium measurements. Wins concentrate on weakly expressed genes, where the measurement is noisiest, and a predictor trained on other regions of the same slide wins on most genes of some slides. We now discuss connections with other work, extensions, and the limitations of our framework and experiments.

### Connection to classical measurement-error theory

The setup of Section 2, in which *O* is a noisy proxy for the latent quantity *T* with *E*[*O*| *T* ] = *T*, is exactly the *classical measurement-error model* of econometrics and epidemiology [28]. In the regression context, the well-known consequence is the *attenuation bias*: regressing on *O* rather than on *T* shrinks the slope coefficient toward zero by a factor of 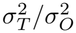, the so-called reliability ratio, whose square root is the quantity Spearman divided by in his correction for attenuation [29]. Our Theorem 1 item 1 shows that this reliability ratio is precisely Corr(*O, T*)^2^, and the parabola threshold Corr(*P, O*) *>* Corr(*O, T*)^2^ separating the two regimes of Figure 1 can therefore be read as: an in silico predictor is more accurate than a single experimental observation if and only if its correlation with the observation exceeds the attenuation factor of using that observation as a proxy for the truth. The framework can thus be viewed as transposing a half-century of measurement-error reasoning from regression coefficients to predictor evaluation, and we expect that other tools from that literature (regression calibration, simulation extrapolation, instrumental variables) will find natural analogs in this context.

### Multiple testing across a gene panel

In typical applications the procedure of Section 4 will be applied to hundreds or thousands of genes simultaneously. The bootstrap furnishes a one-sided *p*-value per gene, and standard multiple-testing corrections apply directly: we recommend controlling the false discovery rate at a chosen level *q* via the Benjamini–Hochberg procedure [30] on the *G* per-gene *p*-values, both because the FDR is the appropriate error criterion for screening and because *p*-values for *distinct* genes can be plausibly modeled as approximately independent (the dependence between 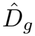 and 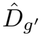 runs only through shared sample noise, since the *g*-th and *g*^*′*^-th observations are at the same spots). Should empirical correlations between gene-level *p*-values be substantial, the more conservative Benjamini–Yekutieli variant could be used instead. We note that the test conservatively favors the experimental observation: a gene flagged as “prediction *>* experiment” at FDR *q* is unlikely to be a false positive, while genes that fail to reject the null are not necessarily ones for which the prediction is worse. For this reason we separate two questions in Section 6: which genes can be named with confidence, answered by FDR control, and on how many genes the prediction wins, answered by the deconvolution estimate 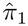 of Section 4.5. On our data the two differ by a factor of two to nine, and a count of rejections should not be read as an estimate of the prevalence of winning genes.

### A split-half estimate of precision

Count splitting also yields an estimator of the precision of the observation that bypasses the plug-in estimators of Section 4.2. By the key identity, *c* := Corr(*h*(*O*^(1)^), *h*(*O*^(2)^)) equals the squared precision of a half-depth observation on any scale. On the count scale, the full observation is the sum of the two halves, and the Spearman–Brown formula of classical test theory gives the precision of the full observation, Corr(*O, T*)^2^ = 2*c/*(1 + *c*); for proportions this holds approximately, since the two halves have nearly equal totals. On the log-count scale, however, log(1 + *O*) is not proportional to log(1 + *O*^(1)^) + log(1 + *O*^(2)^) and the extrapolation from half to full depth is not justified. This estimator still relies on Poisson noise, which makes the two halves independent given *T*, but not on the Gamma model of the logarithmic plug-in. On our prostate data, it agreed closely with the plug-in estimators, but we have not studied its bias and variance, and leave a systematic comparison to future work.

### Evaluating foundation models

The criterion needs no training data, and so applies as is to a foundation model used zero-shot. It then answers a question that a plain correlation with the measurement cannot: not only whether the model’s predictions agree with the measurement, but whether they are closer to the truth than the measurement is. Our results on M-Optimus illustrate two consequences. First, the same predictor can beat one technology and not another, so that a ranking of models by their correlation with the measurement mixes the quality of the model with the precision of the measurement; on Xenium, a prediction with a higher correlation than on Visium wins far less often. Second, on the log-count scale part of a prediction’s success can come from predicting spot depth rather than gene-specific expression (Section 6.3); the proportion scale, or a partial correlation given depth, guards against this. We expect that both precautions will matter in benchmarks of histology-to-expression models, whether zero-shot or trained.

### Beyond a single observation per spot

Some experimental designs provide multiple replicate observations *O*_1_, …, *O*_*K*_ at the same spot, either through serial sections, spike-ins, or technical replicates. Their average 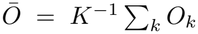 has conditional variance 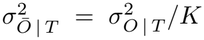, so by Theorem 1 item 1,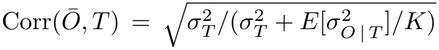 which approaches 1 as *K → ∞* and shifts the parabola threshold accordingly. The framework therefore offers a principled way to compare the relative cost-effectiveness of investing in additional sequencing depth (which increases *K* and therefore Corr(*Ō, T*)) versus investing in a better in silico predictor (which increases Corr(*P, T*)).

### Other dependence measures

We have used Pearson correlation throughout, both because it admits the clean multiplicative identity (18) and because it is the standard performance metric in the H&E-to-ST prediction literature [13]. The identity does not, however, hold for Spearman correlation or other rank-based measures, which are sometimes preferred for ST data because of their robustness to the count-data marginals. Whether an analogous criterion can be derived for Spearman—or for nonparametric measures of dependence such as distance correlation or HSIC—is an interesting open question.

### Limitations of the framework

Two assumptions of Section 2 may be violated in practice. First, *E*[*O*|*T* ] = *T* excludes systematic capture-efficiency biases: if the probability that a transcript is captured depends on *T* itself (saturation at high expression, or technology-specific dropout at low expression), then *E*[*O*| *T* ] ≠ *T* and the precision Corr(*O*, *T*) no longer equals the parabola threshold. The framework can be salvaged by redefining the “truth” as the conditional mean *φ*(*T*) := *E*[*O* | *T* ] and re-running the analysis with *φ*(*T*) in place of *T* throughout (the proof of Theorem 1 carries through unchanged), but this changes the biological interpretation of the test from a statement about *T* to a statement about *φ*(*T*). More generally, all our estimators rely on the Poisson (or binomial) model of measurement noise; extra-Poisson noise at the spot level, such as variation in capture efficiency, is absorbed into *T*, which makes the observation look more precise than it is and the test conservative, but also changes what is meant by the truth. Second, the conditional independence *O* ╨ *P* | *T* excludes *leakage*: if the predictor was trained on the same spots on which it is evaluated, or on their immediate neighbours, or on a slide processed in the same batch with shared technical artifacts, then *P* may correlate with *O* through pathways other than *T*, inflating Corr(*P, O*) and misleadingly suggesting that the prediction beats the experiment. Predictions should therefore be evaluated on spots held out from training, with a spatial buffer when training and test spots come from the same slide, and ideally on independent cohorts when batch effects are a concern. Both failure modes are diagnosable: the first leaves a fingerprint in the marginal distribution of *O* (a deviation from the variance-mean relationship of the assumed noise model), the second in the distribution of 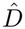 across genes (a left-skewed bulk of values pushed against the parabola). Finally, the conclusion depends on the scale on which the truth is defined: the proportion and log-count scales flag different genes, and the log-count scale partly rewards the prediction of spot depth (Section 6.3).

### Limitations of our experiments

The cross-patient benchmark involves only two patients, both with prostate adenocarcinoma, so the fractions of Table 4 should not be read as general figures; their large variation between slides already shows that they depend on the tissue section and its sequencing depth. Most images of patient 1 were scanned at a lower resolution than the model expects and had to be resampled, which may lower the quality of the predictions on that patient. Our trained predictor is a ridge regression on foundation-model embeddings, a simple and standard choice rather than the best possible predictor; better predictors can only enlarge the set of genes on which the prediction wins. The zero-shot predictor is a single model, tested only on the genes it predicts and on a small number of slides outside prostate; our results say how often it beats the measurement on these slides, not how it compares with other models. The within-slide setting rests on three slides. Finally, the estimated fractions 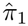 assume normally distributed estimation errors with the bootstrap standard errors, and inherit any bias of the plug-in estimators of precision; the per-gene rejections are less sensitive to these assumptions and remain a conservative lower bound.

## Data availability

### Spatial transcriptomics data

Dataset A is the PRAD task of HEST-Benchmark, downloaded with its official patient-stratified splits from the Hugging Face dataset `MahmoodLab/hest-bench`; the corresponding H&E images, count matrices and metadata (slides MEND139 to MEND162) were downloaded from the HEST-1k dataset `MahmoodLab/hest` on Hugging Face [12], and originate from Erickson et al. [25]. The slides ZEN36, TENX95, TENX111, TENX116, TENX118, TENX141, TENX143, TENX157 and TENX158 of dataset B were downloaded from the same HEST-1k dataset; ZEN36 originates from Valdeolivas et al. [26], the Xenium slides from public datasets of 10x Genomics. BRCA10X is the 10x Genomics dataset “Human Breast Cancer: Visium Fresh Frozen, Whole Transcriptome” (Space Ranger 1.3.0), whose count matrix, spot positions and full-resolution H&E image were downloaded from https://cf.10xgenomics.com/samples/spatial-exp/1.3.0/Visium_Human_Breast_Cancer/.

#### M-Optimus

Embeddings and zero-shot predictions were computed with the Bioptimus SDK version 1.5 (Python package `bioptimus-sdk`), on an AWS SageMaker endpoint deployed from the M-Optimus model package obtained from AWS Marketplace (https://aws.amazon.com/marketplace/pp/prodview-vuclgz3jkjh7e). Documentation of the model, the SDK and the available access routes is at https://docs.bioptimus.com.

## Competing interests

The author is a co-founder and CEO of Bioptimus, which develops the M-Optimus foundation model evaluated in this work, and holds equity in the company.

## Acknowledgements

The author used Claude (Anthropic), an AI assistant, during this work, in particular to implement and run the experiments. The author thanks all colleagues at Bioptimus for helpful conversations, in particular Lukas Balles, Felipe Llinares, Rodolphe Jenatton, Zelda Mariet, Alex Immer, Anna Schaar, Laura Martens, Tobias Heinen and Jeanne Inchauspé.

## A Proof of Theorem 1

We collect first two elementary lemmas, then assemble the three statements.

### A.1 Technical lemmas

The proof relies on two classical decomposition identities, recorded here for convenience.

#### Lemma 1

(Laws of total covariance and total variance). *For any square-integrable random variables X, Y and any random variable Z defined on the same probability space*,

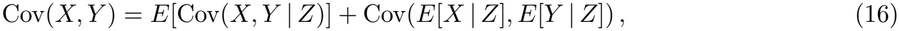

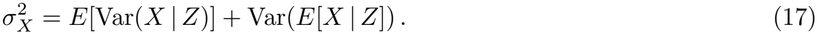

*Identity (17) is the special case Y* = *X of (16)*.

The second lemma exploits the conditional independence assumption *O* ╨ *P* |*T* together with *E*[*O*|*T* ] = *T* to reduce Cov(*O, P*) to a simpler quantity.

#### Lemma 2.

*Under the assumptions of Section 2 (namely O* ╨ *P* | *T and E*[*O* | *T* ] = *T)*,

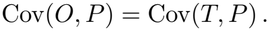

*Proof*. By the law of total covariance (16) applied with *X* = *O, Y* = *P, Z* = *T*,

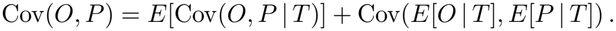

The conditional independence *O* ╨ *P* | *T* gives Cov(*O, P* | *T*) = 0, so the first term vanishes. The assumption *E*[*O* | *T* ] = *T* gives Cov(*E*[*O* | *T* ], *E*[*P* | *T* ]) = Cov(*T, E*[*P* | *T* ]). By the tower property,

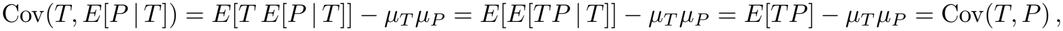

which proves the claim.

### A.2 Proof of item 1: precision of the experimental observations

Applying Lemma 2 with *P* replaced by *T* (the assumption *O* ⫫ *T* |*T* holds trivially since any random variable is conditionally independent of itself given the *σ*-algebra it generates),

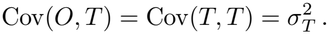

By the law of total variance (17) applied with *X* = *O* and *Z* = *T*, together with *E*[*O* | *T* ] = *T*,

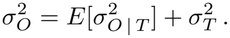

Combining these two identities yields

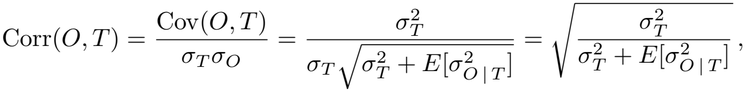

which is (1).

### A.3 The key identity

Items 2 and 3 of Theorem 1 follow from a single multiplicative identity relating the three pairwise correlations, which we state separately as it is the cleanest summary of the result.

#### Lemma 3

(Key identity). *Under the assumptions of Section 2 and the additional hypothesis σ*_*T*_ *>* 0 *and σ*_*P*_ *>* 0,

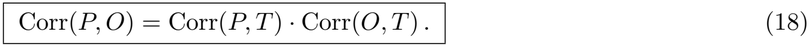

*Proof*. Combining Lemma 2 and item 1 of Theorem 1,

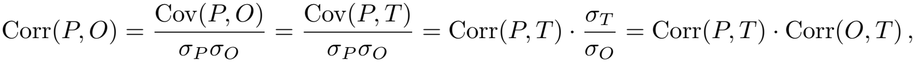

where the last step uses item 1 in the form *σ*_*T*_ */σ*_*O*_ = Corr(*O, T*). The assumption *σ*_*T*_ *>* 0 ensures *σ*_*O*_ *>* 0 via item 1, so all three correlations are well-defined.

### A.4 Proof of item 2: characterization of perfect prediction

Under the hypothesis *σ*_*T*_ *>* 0, item 1 gives Corr(*O, T*) *>* 0, so dividing the key identity (18) by Corr(*O, T*) yields Corr(*P, T*) = Corr(*P, O*)*/*Corr(*O, T*). Hence Corr(*P, T*) = 1 if and only if Corr(*P, O*) = Corr(*O, T*), which is (2).

### A.5 Proof of item 3: when is prediction better than measurement?

Under the hypothesis *σ*_*T*_ *>* 0, item 1 gives Corr(*O, T*) *>* 0, so we may divide the key identity (18) and obtain

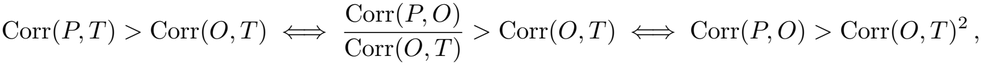

which is (3) and concludes the proof of Theorem 1.

## B Supplementary figures and tables

## Notes

### Summary of Updates

Added zero-shot evaluation of the M-Optimus foundation model on Visium and Xenium data; an empirical Bayes estimate of the fraction of genes on which prediction beats measurement, validated in simulation; analyses of what drives it (expression level, technology, predictor) and of genes that win consistently across slides; reorganized results and discussion.

